# Individual Differences in Striatal Activity–Motor Performance Relationships across Functional Subregions

**DOI:** 10.64898/2026.12.29.777093

**Authors:** Guy-Shlomo Baz, Tamir Scherf, Rita Schmidt

## Abstract

Understanding how neural activity relates to individual motor performance during learning remains a major challenge, particularly within the striatum, where limited functional sensitivity complicates the characterization of spatially localized responses. Here, we combined 7 T functional MRI with rapid temporal sampling (TR = 300 ms) and NORDIC denoising to investigate striatal activity–behaviour relationships during early motor sequence learning in 39 participants. By preserving unsmoothed voxelwise information and extracting functional responses at the individual level, we identified associations between striatal activity and motor performance without relying on group-averaged activation maps. Lower striatal activity was associated with better motor performance across individuals, while practice-related reductions in activity correlated with within-participant behavioural improvements. Both relationships were strongest in associative rather than sensorimotor territories. Complementary representational similarity analysis revealed widespread reorganization of striatal activity patterns, with performance-related associations extending into sensorimotor territories. Activity–behaviour correlations were additionally observed in smaller basal ganglia nuclei. Together, our findings reveal distinct spatial distributions of performance-related striatal activity and representational changes, highlighting the potential of high-sensitivity, individual-level imaging to advance our understanding of motor learning.

## Introduction

Motor learning provides a powerful model for studying experience-dependent brain plasticity and involves interactions across cortical, cerebellar, and basal-ganglia circuits [1], [2], [3], [4], [5]. The striatum, the principal input structure of the basal ganglia, plays a prominent role throughout motor sequence learning, including during early acquisition, when new movement patterns are established and performance improves rapidly. Neuroimaging studies have demonstrated striatal recruitment during sequence learning [6], engagement of distinct basal-ganglia territories across learning stages [7], and functional reorganization with continued practice [8]. Moreover, discrete finger sequences have been shown to be represented within the striatum [9], supporting its involvement in sequence-specific motor processing. Recent studies have further revealed the functional and microstructural heterogeneity of the human striatum, including distinct connectivity gradients, associative territories and specialized motor-related functions [10], [11], [12], [13].

A recent study has focused on short-timescale neural changes occurring within a single learning session, demonstrating rapid modulation of cortical and cerebellar activity [14]. Yet, the relationship between striatal activity and behavioral performance over these short timescales remains insufficiently characterized, particularly at the individual level.

Motor performance and learning trajectories vary substantially across individuals, including differences in baseline performance, learning rate, and magnitude of improvement. Previous studies have identified structural and functional correlates of these individual differences [15], [16], [17]. This variability raises two important questions: whether individuals with better motor performance or faster learning exhibit different levels of striatal activity and whether this activity can be localized to specific striatal subregions. Addressing these questions requires reliable individual-level measurements of striatal activity. However, most previous neuroimaging studies have relied on group-level analyses, which may obscure spatially localized or individually variable responses. Improved functional sensitivity is therefore essential for resolving striatal activity–behavior relationships across individuals, identifying their anatomical specificity, and tracking their evolution during short-timescale motor learning.

Obtaining such measurements is particularly challenging in subcortical structures, where small nuclei and high iron concentrations can limit the functional sensitivity of conventional MRI. Ultra-high-field imaging at 7 T offers important advantages, with studies demonstrating improved functional measurements in these regions [18], advances in multi-echo simultaneous multi-slice acquisition [19], and optimized protocols for simultaneous imaging of cortical and subcortical structures [20]. Rapid temporal sampling provides an additional advantage by increasing the number of observations obtained within a given experimental period and enabling more precise characterization of temporal dynamics [21]. Recent advances in submillimeter-resolution and ultrafast fMRI have further demonstrated the potential to resolve fine-scale subcortical pathways and temporal dynamics of neural processing [22], [23]. Together, ultra-high-field sensitivity and fast temporal sampling provide an opportunity to investigate striatal activity–behavior relationships with substantially greater specificity at the level of individual participants.

Here, we combined fast repetition time (TR = 300 ms) fMRI at 7 T with NOise Reduction with DIstribution Corrected (NORDIC) denoising[24], [25] to enhance functional sensitivity in the basal ganglia. We compared fast-TR fMRI with multi-echo acquisition processed using the same denoising approach and found substantially higher temporal signal-to-noise ratio (tSNR) efficiency (tSNR/√TR) across basal ganglia regions with fast-TR fMRI.

Leveraging this improved sensitivity, we investigated the relationship between striatal activity and individual motor performance during short-timescale motor sequence learning using a visually cued, paced finger-tapping task. Correlations were computed directly from a subset of significantly activated voxels, without group-level averaging analysis or spatial smoothing. Using functional atlas-based parcellation, we investigated the anatomical specificity of these associations across striatal subregions. We further employed multivariate representational similarity analysis (RSA) to characterize how striatal activity patterns evolved with repeated motor sequence performance and whether these representational changes were associated with behavior. We extended these analyses to smaller basal-ganglia nuclei, where reliable individual-level functional measurements remain particularly challenging. Together, our approach enabled us to characterize the spatial and functional specificity of activity–behavior relationships across the striatum and smaller basal-ganglia structures, while exploring the hypothesis that interindividual differences in motor performance and learning-related changes within individuals may follow a common striatal activity–performance relationship.

## Results

### Fast-TR fMRI with NORDIC denoising enhances basal ganglia sensitivity

The high iron content and consequently short T2* relaxation times of several basal ganglia nuclei pose substantial challenges for achieving the functional sensitivity required to resolve neural activity in these regions. To address this limitation, we evaluated fast-TR fMRI against multi-echo echo-planar imaging (ME-EPI), an established approach for improving functional signal quality in deep grey matter. To maximize sensitivity, both acquisitions were processed using NOise Reduction with DIstribution Corrected (NORDIC) PCA denoising and compared in four participants (n = 4). To account for differences in temporal sampling, temporal signal-to-noise ratio (tSNR) efficiency was calculated as: 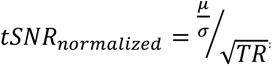 , where μ and σ represent the temporal mean and standard deviation of the signal, respectively, and TR is the volume acquisition repetition time. Optimization of NORDIC denoising parameters identified an 11-voxel patch size that improved tSNR across basal ganglia regions compared with the default settings (Supplementary Figure S1). Across pooled voxels within basal ganglia regions of interest (ROIs), fast-TR fMRI yielded higher median normalized tSNR than ME-EPI, with 1.55-, 1.53-, 1.38-, 1.84- and 1.43-fold increases in the striatum, external globus pallidus (GPe), internal globus pallidus (GPi), subthalamic nucleus (STN) and substantia nigra (SN), respectively (Fig. 1a). Notably, NORDIC denoising more effectively leveraged the greater number of acquisitions in fast-TR fMRI, yielding larger relative gains in normalized tSNR than in ME-EPI across all ROIs, with gain ratios of 1.39, 1.39, 1.35, 1.3, and 1.33, respectively. These findings indicate that fast-TR acquisition combined with NORDIC denoising provides improved temporal signal stability in basal ganglia structures, potentially benefiting individual-level functional measurements in regions with challenging signal characteristics.

**Figure 1:**
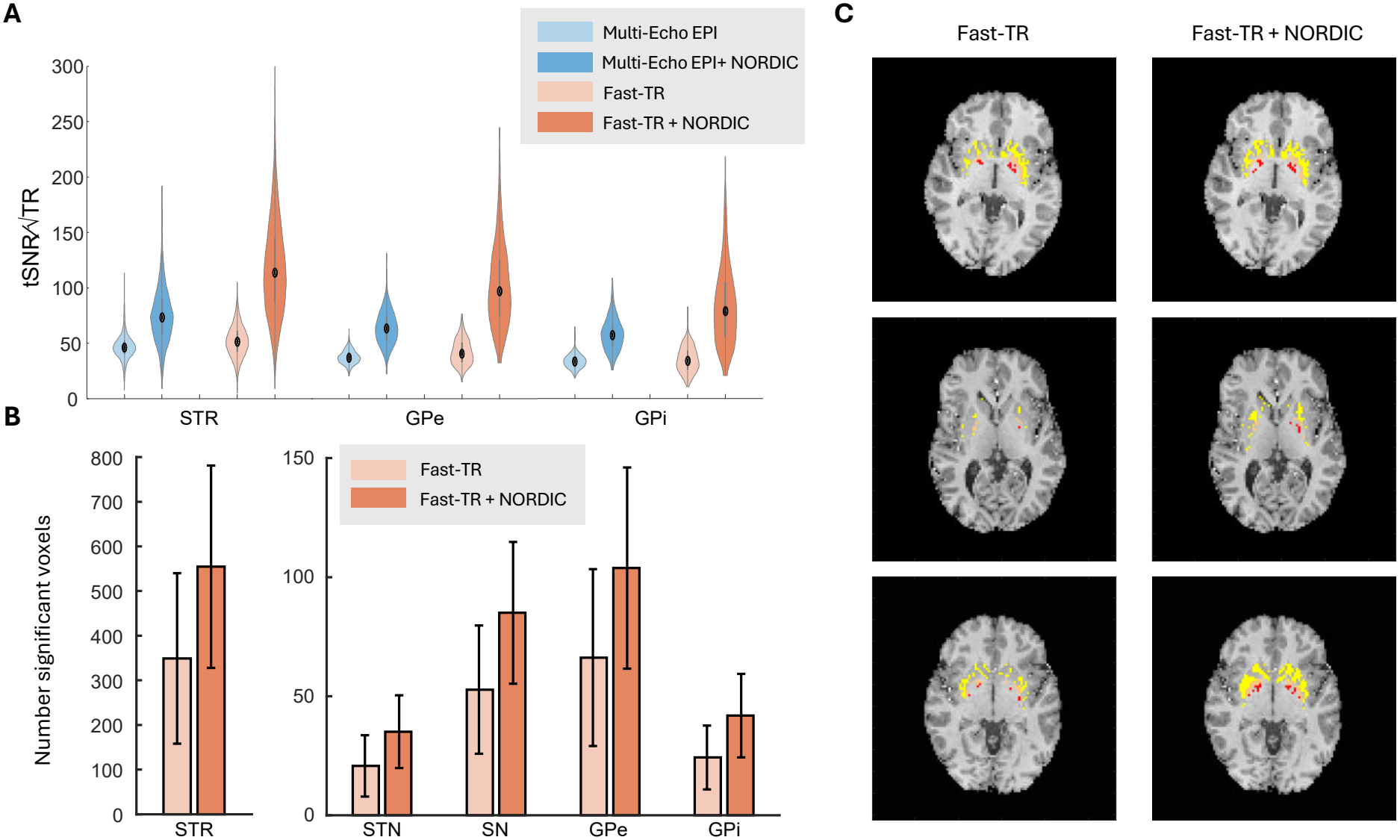
Performance of fast-TR EPI acquisition combined with NORDIC denoising in the basal ganglia. A, Temporal signal-to-noise ratio efficiency (tSNR/√TR) for fast-TR and multi-echo EPI acquisitions, with and without NORDIC denoising, in the striatum (STR), external globus pallidus (GPe) and internal globus pallidus (GPi). B, Number of significantly activated voxels (t > 2, first-level general linear model) during a single task run using fast-TR EPI with and without NORDIC denoising. C, Representative slices from three participants showing significantly activated voxels (t > 2) in the STR, GPe and GPi, with and without NORDIC denoising. Colored overlays indicate anatomical regions of interest: STR (yellow), GPe (copper) and GPi (red). Together, these results demonstrate increased tSNR efficiency with fast-TR acquisition and improved detection of task-related activation following NORDIC denoising.

We next assessed whether NORDIC denoising improved the detection of task-related activity in the main study cohort of 39 participants scanned using fast-TR fMRI. Compared with the corresponding data without denoising, NORDIC consistently increased the extent of significant activation (t > 2) across all examined basal ganglia regions (Fig. 1b). The mean number of significantly activated voxels increased by factors of 1.59 in the striatum, 1.57 in the GPe, 1.72 in the GPi, 1.69 in the STN and 1.61 in the SN. Together, these findings demonstrate improved temporal signal stability and increased detection of task-related responses with fast-TR acquisition and NORDIC denoising, supporting their application to individual-level analyses of basal ganglia activity.

### Striatal activity decreases alongside improvements in motor performance

To establish a behavioral basis for investigating striatal activity–performance relationships, we first characterized motor sequence learning across participants and runs. Across runs, complex sequence tapping resulted in more errors (*F(1, 464) = 40.05, p =*5.85e-10) and longer mean reaction times (*F(1, 464) =* 14.44*, p =* 1.64e-04) than simple sequence tapping. Performance improved with practice, with the mean number of errors across participants in the complex condition decreasing from 2.78 ± 3.53 to 1.39 ± 2.07 over successive runs (*F(1,* 464*) =* 30.65*, P =* 5.17e-08). This reduction in errors was more pronounced for complex than for simple sequence (*F(1,464) =* 13.73*, P =* 2.36e-04). Mean reaction times also decreased across runs from 0.36 ± 0.16 sec to 0.25 ± 0.12 sec in the complex condition (*F(1,464) =* 70.84*, P=*4.86e-16), with no significant condition × run interaction (*F(1,464) =* 3.49*, P =* 6.25e-02). To integrate speed and accuracy into a single performance measure, we calculated the Linear Integrated Speed–Accuracy Score (LISAS) [26]. In the complex condition, LISAS values ranged from 0.05 to 1.02 s, reflecting substantial interindividual variability and practice-related improvements. Mean LISAS decreased in the complex condition from 0.46 ± 0.25 s in the first run to 0.31 ± 0.16 s in the third run, accompanied by reduced interindividual variability.

We next examined whether striatal activity exhibited corresponding changes during learning. Percent signal change (PSC), averaged across functionally active voxels throughout the striatum, was higher during complex than simple sequence tapping (*F(,240) =* 36.82*, p =* 5.01e-09). Striatal PSC decreased across runs (*F(2, 240) =* 6.72*, p =* 1.45e-03), independently of sequence complexity (condition × run interaction: *F(2, 240) =* 0.33*, p =* 7.19e-01). This reduction was most pronounced early in learning: paired comparisons revealed significant decreases between the first and second runs for both simple (*t(40) = 3.54, p = 1e-3*) and complex sequences (*t(40) = 3.6, p = 8.6e-04*), with no significant differences between the second and third runs (Supplementary Figure S2).

To determine whether striatal activity was associated with motor performance, we examined relationships between PSC and behavioral measures across participants and all three runs, including reaction time, number of errors and the Linear Integrated Speed–Accuracy Score (LISAS), which combines speed and accuracy. Striatal PSC correlated positively with reaction time (*r = 0.24, p = 8.3e-3*; Fig. 2e), indicating that greater striatal responses were associated with poorer performance. Although the pooled Pearson correlation with the number of errors was not significant (Fig.2e), the mixed-effects analysis accounting for repeated measurements revealed a significant association (Supplementary Table S1). Striatal PSC correlated positively with LISAS (*r = 0.19, p = 3.9e-2*), and this association remained significant after accounting for participant-level repeated measures (*F(1, 115) = 12.19, P = 6.8e-4*). Together, these findings indicate that reductions in striatal activity accompanied behavioral improvement during early motor sequence learning. Correlations calculated separately for individual runs showed comparable effect sizes (Fig. 2f).

**Figure 2:**
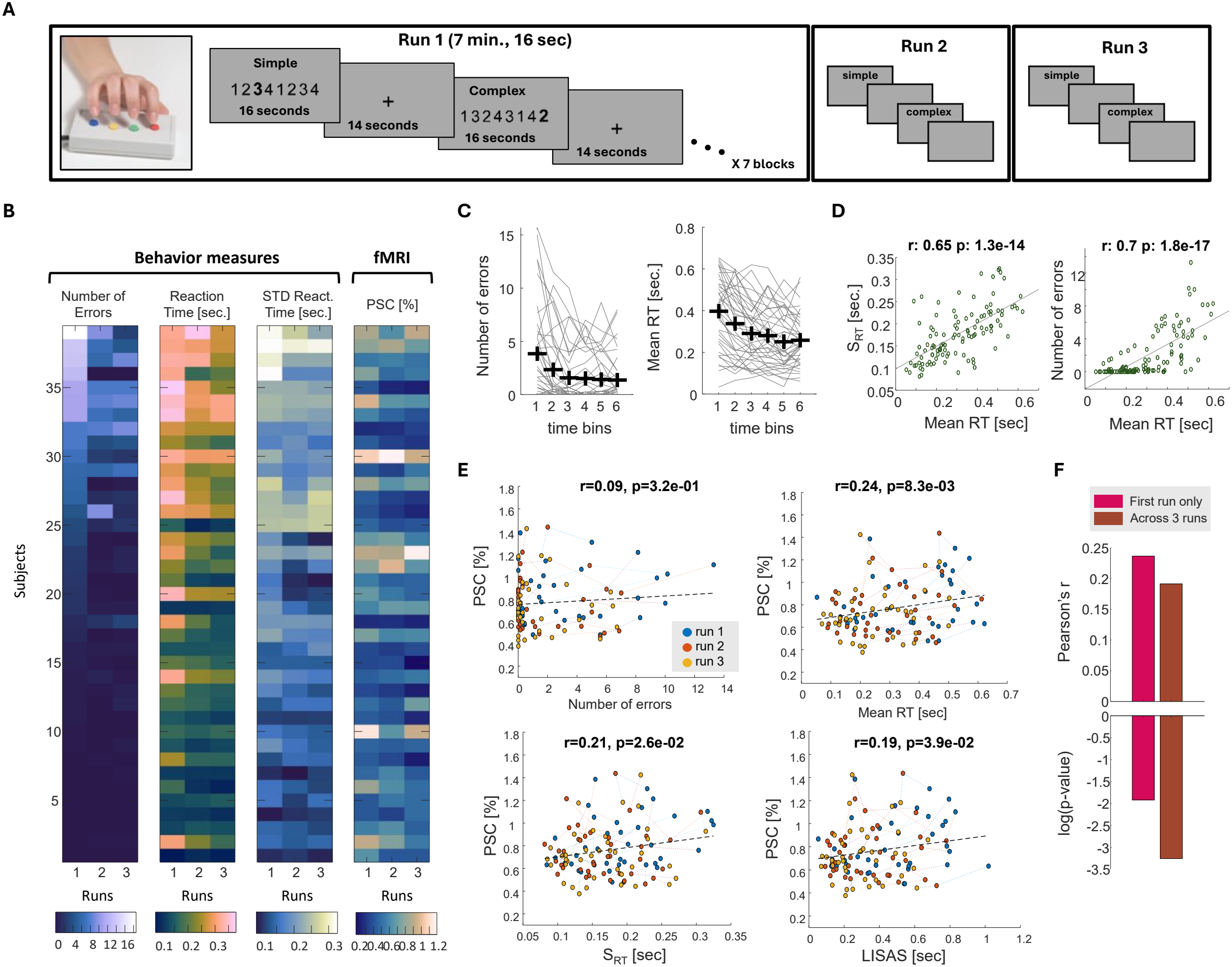
Motor sequence learning, behavioural measures during complex sequence tapping and striatal activity–performance relationships. A, Visually cued finger-tapping task comprising three runs of interleaved simple and complex sequences (seven 16-s blocks per condition per run, separated by 14-s rest periods). B, Heatmaps of individual behavioural measures (errors, mean reaction time (RT) and RT standard deviation (S_RT_)) and striatal percent signal change (PSC) across runs, sorted by first-run errors. C, Individual and mean RTs and errors across six time points (two per run). D, Correlations between behavioural measures. E, Striatal PSC–performance relationships, with dashed lines connecting repeated measurements from each participant. F, Pearson correlation coefficients and corresponding *P* values for PSC versus LISAS in the first run and across all three runs.

### Functional striatal subregions exhibit distinct activity–performance correlations

We next investigated whether striatal activity–performance relationships differed across functional territories. Using a connectivity-based parcellation [27], we divided the striatum in each hemisphere into five functional subregions corresponding to somatomotor, attention, limbic, frontoparietal and default-mode networks (Fig. 3a). For each participant, subregion and run, we averaged PSC across active voxels and related these values to motor performance, quantified using LISAS.

**Figure 3:**
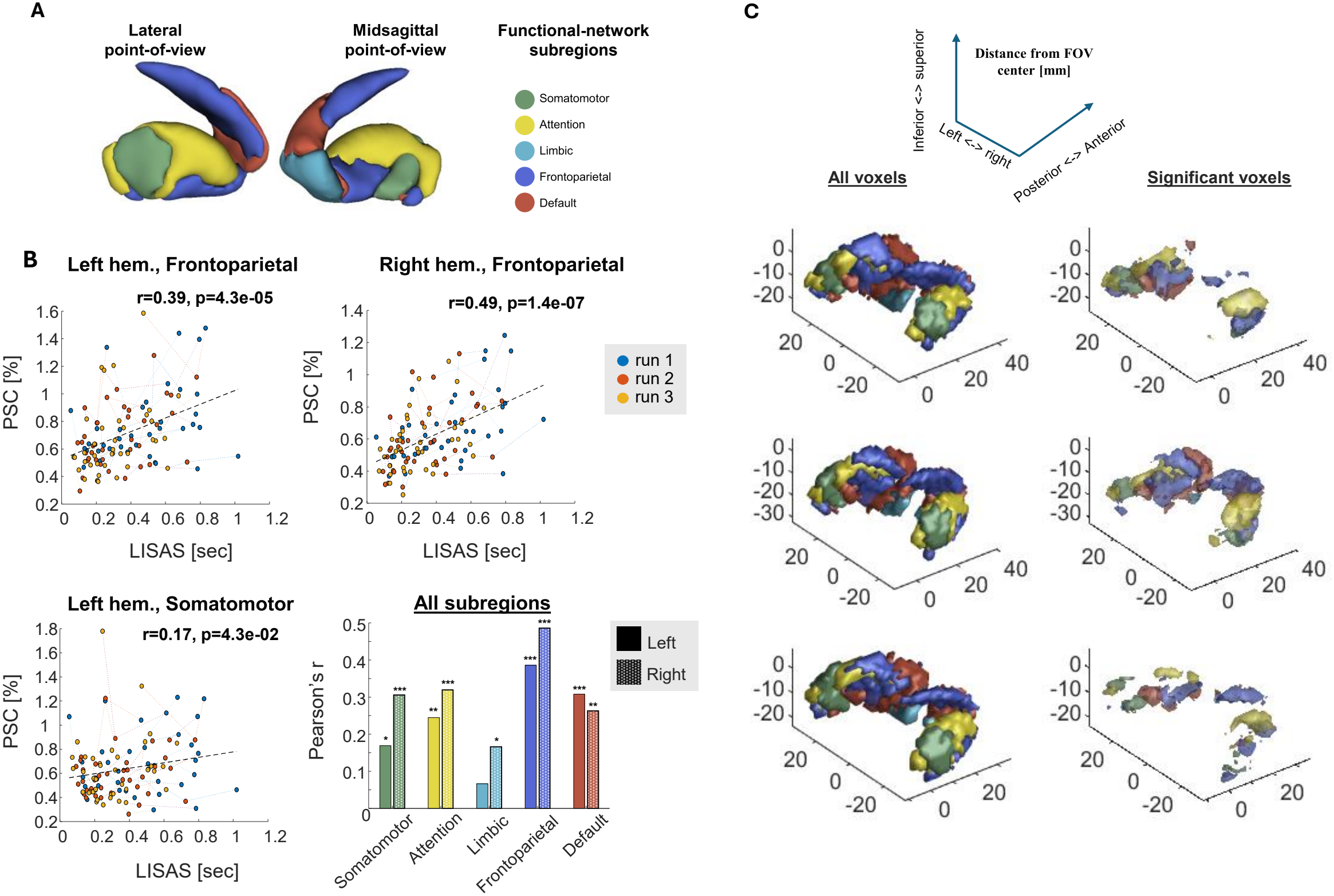
Activity–performance associations across functional striatal subregions. A, Three-dimensional rendering of the five functionally defined striatal subregions. B, Correlations between percent signal change (PSC) and motor performance (LISAS) in the bilateral frontoparietal and left somatomotor territories, alongside Pearson correlation coefficients for all striatal subregions. Asterisks indicate significance levels - * for p < 0.05, ** for p<0.01, *** for p<0.001. C, Three-dimensional renderings of functional striatal subregions and significantly activated voxels in three representative participants.

Activity–performance correlations varied across striatal territories (Fig. 3), with the strongest associations observed in associative regions, particularly the bilateral frontoparietal territories. By contrast, the contralateral (left) somatomotor territory exhibited a relatively weak association. Linear mixed-effects analyses accounting for repeated observations confirmed significant activity–performance relationships in the ipsilateral frontoparietal and default-mode territories (Supplementary Table S2, S3). These findings indicate that the relationship between striatal response magnitude and motor performance is spatially heterogeneous, with prominent contributions from associative striatal regions.

### Learning-related changes in striatal activity reflect individual motor performance improvements

To determine whether striatal activity tracked individual learning trajectories, we performed a repeated-measures analysis after removing participant-specific means (Figure 4a-b and Supplementary Tables S4, S5). Within-participant changes in striatal activity correlated with behavioural improvements during practice, with a spatial distribution of correlations similar to that observed between participants. Associations were strongest in the right frontoparietal territory and relatively weak in the left somatomotor territory.

**Figure 4:**
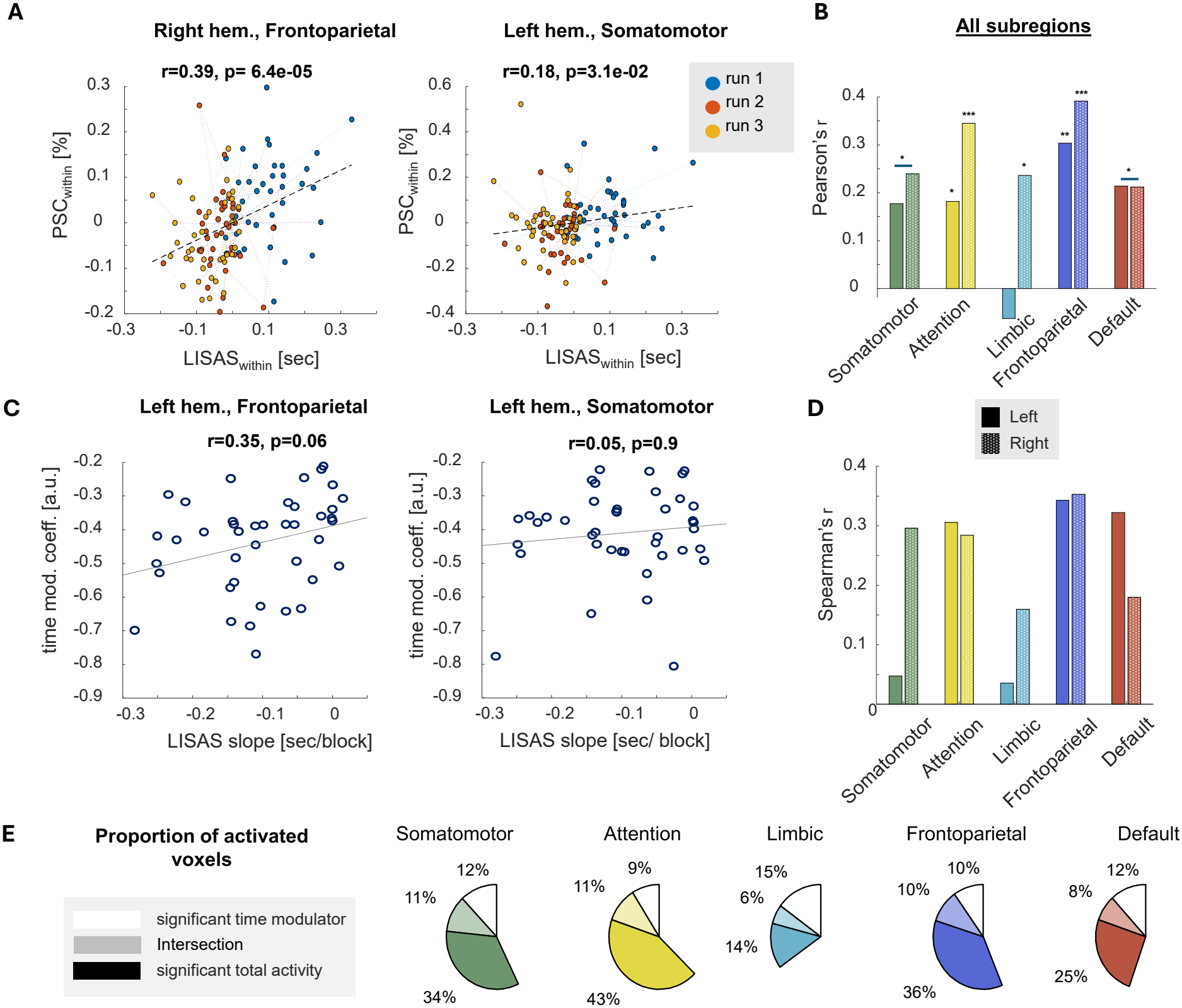
Associations between learning-related changes in striatal activity and motor performance across functional subregions. A, Scatterplots of Participant-mean-centered PSC (PSC_within_) versus participant-mean-centered LISAS (LISAS_within_) in the right frontoparietal and left somatomotor territories. B, Corresponding Pearson correlation coefficients for all striatal subregions (B). Participant-mean-centered values were defined for participant i and run j 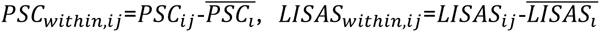, where the overbar denotes the participant-specific mean across the three runs. Asterisks indicate significance levels - * for p < 0.05, ** for p<0.01, *** for p<0.001. C, Representative scatterplots of temporal parametric-modulation coefficients against LISAS slope in the left somatomotor and frontoparietal territories. The somatomotor territory showed no significant correlation, whereas the frontoparietal territory exhibited decreasing temporal-modulation coefficients with decreasing LISAS. D, Spearman correlation coefficients between striatal activity modulation and behavioural learning rates across all functional striatal subregions. **E**, Pie charts showing the proportions of voxels with significant task activation (t > 2), significant temporal modulation (t > 2), and their overlap during complex sequence tapping.

As a complementary approach to characterize individual learning trajectories, we incorporated a linear temporal parametric modulator into the first-level general linear model (GLM) in SPM. The corresponding regression coefficient - β_learning_ - quantified the direction and magnitude of changes in task-related BOLD responses across successive finger-tapping blocks. Across the functionally parcellated striatal subregions, 20–23% of voxels exhibited significant decreases in activity over time (Fig. 4e). To examine whether functional and behavioral learning rates were associated, we estimated individual behavioral learning rates from the slope of LISAS across successive blocks over all three runs and correlated these with the corresponding β_learning_ coefficients averaged within each of the five functional striatal territories over significant β_learning_ voxels (t>2). Consistent with the activity–performance findings, the strongest correlations were observed in associative striatal territories (Fig. 4d), although these associations reached only trend-level significance. These observations provide complementary evidence that learning-related changes in striatal activity track individual motor learning trajectories.

### Shared striatal activity–performance relationship across individuals and learning stages

To further examine whether individual differences in motor performance and learning-related changes within participants follow a common striatal activity–performance relationship, we hypothesized that striatal activity reflects the current level of motor performance, regardless of whether performance differences arise between individuals or through learning within the same individual. According to this hypothesis, a participant at a later learning stage may exhibit striatal activity comparable to that of another participant who achieves a similar performance level at an earlier stage. Thus, repeated measurements during learning may occupy different positions along the same activity–performance relationship observed across individuals, rather than following separate participant- or learning-stage-specific trajectories.

To explore this hypothesis, we performed an exploratory analysis focusing on the right frontoparietal striatal subregion, which exhibited the strongest activity–performance correlation, and performed independent linear regressions of PSC against LISAS for each of the three runs. These regressions yielded similar slopes (β₁ = 0.461, 0.453 and 0.438) and intercepts (β₀ = 0.449, 0.435 and 0.442) (Supplementary Fig. S3). We further applied linear mixed-effects regression accounting for repeated measurements, separately estimating between-participant and within-participant activity–performance associations. Both regression slopes were positive and significant (β_between = 0.486, P = 4.35 × 10⁻⁴; β_within = 0.385, P = 2.97 × 10⁻⁴), with no statistically significant difference between them (P = 0.551). The consistency of regression slopes and intercepts across runs, together with the comparable between-participant and within-participant slopes, supports the possibility of a shared striatal activity–performance relationship across individuals and learning stages. However, the absence of a significant slope difference does not establish equivalence, and further longitudinal experiments are required to determine whether this relationship is independent of learning stage.

### Multivoxel similarity analysis reveals widespread striatal representational changes associated with motor performance

To further characterize learning-related changes, we used multivariate representational similarity analysis (RSA) to examine how spatial activity patterns evolved with repeated motor sequence performance. Mahalanobis distances (D_M_) were calculated between simple and complex sequence tapping conditions across three task runs, yielding a 6 × 6 representational dissimilarity matrix (RDM) for each participant and functional striatal subregion (Fig. 5a).

**Figure 5:**
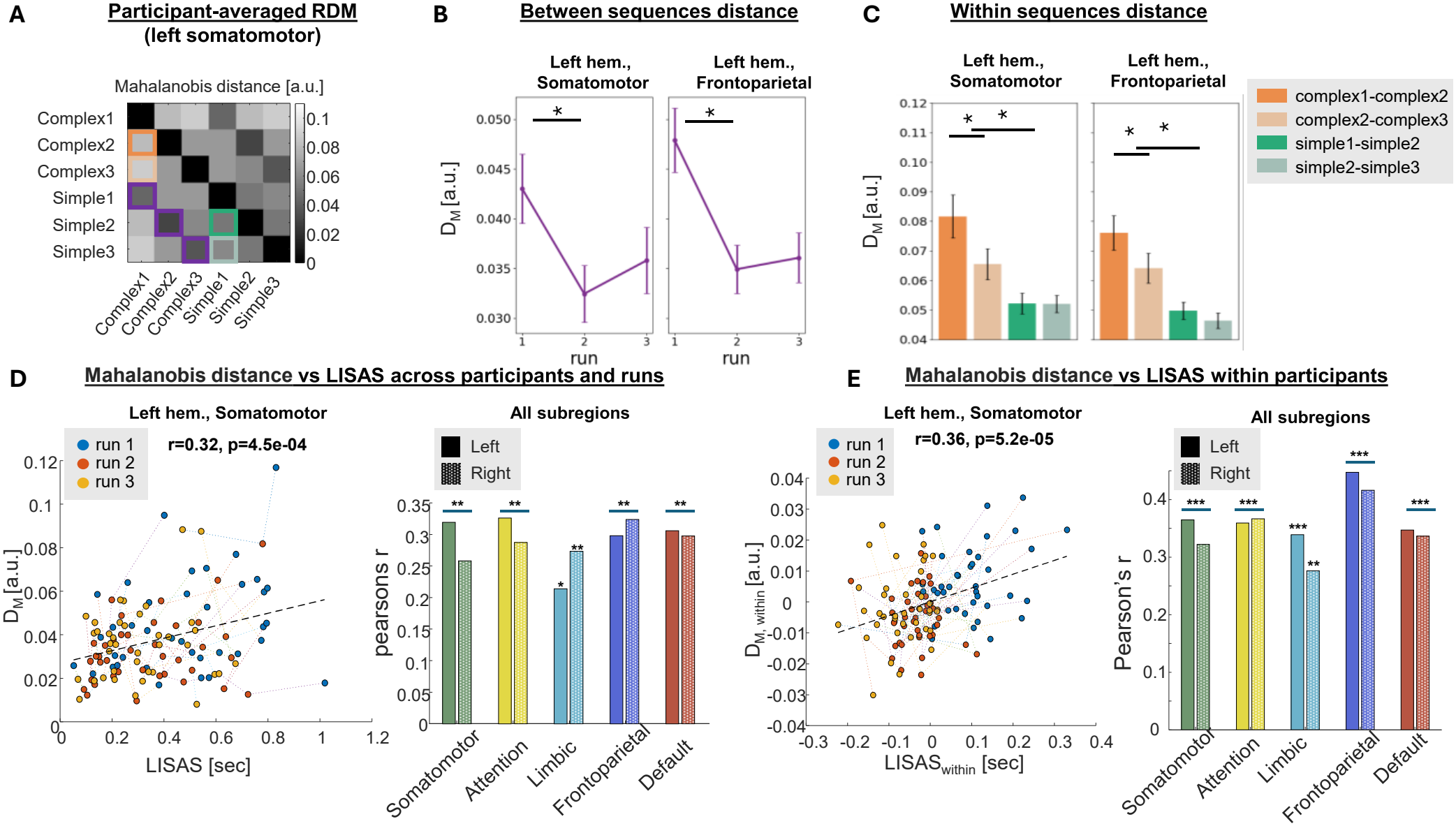
**Representational similarity analysis across striatal subregions**. A, Participant-averaged representational dissimilarity matrix (RDM) for the left somatomotor subregion across conditions and runs. Two orange and two green boxes highlight the dissimilarity measures analysed in subsequent panels. B, Cross-condition dissimilarity across runs, showing reduced differentiation between simple and complex sequences with practice. C, Within-condition dissimilarity across runs in left somatomotor and frontoparietal subregions, showing greater changes for complex sequences, particularly between runs 1 and 2. D, Scatterplot of cross-condition Mahalanobis distance (D_M_) versus complex-sequence motor performance (LISAS) across participants and runs and corresponding Pearson correlation coefficients for all striatal subregions. E, Within-participant analysis using participant-mean-centered Mahalanobis distance (D_M,within_) and LISAS_within_, with Pearson correlation coefficients for all striatal subregions. Asterisks indicate significance levels - * for p < 0.05, ** for p<0.01, *** for p<0.001.

Representational changes differed between sequence conditions. Across all striatal subregions, within-sequence dissimilarity across runs was greater for complex than simple sequences (Fig. 5c and Supplementary Table S6). Within the complex sequence, representational changes were greater between the first and second runs than between the second and third runs in all subregions excluding the ipsilateral somatomotor region. These findings indicate that striatal activity patterns underwent their largest changes during the initial phase of complex sequence acquisition.

Concurrently, the representational distance between simple and complex sequences decreased from the first to the second run across all subregions (Fig. 5b and Supplementary Table S7). This convergence indicates that sequence-specific activity patterns became less differentiated with practice.

Finally, we examined whether complex-to-simple representational dissimilarity was associated with individual motor performance during complex sequence tapping. To isolate within-participant associations, both dissimilarity and LISAS were participant-mean-centered, as described in the previous section. Significant dissimilarity–performance correlations were observed across participants and runs in nearly all striatal subregions, with widespread associations also observed after participant-mean-centering (Fig. 5d-e). Within-participants correlations were strongest in the contralateral frontoparietal subregion (*r=0.45, p=4.3e-07*), and weakest in the limbic territory (*r* = 0.28, *P* = 2.6e-3). These findings reveal widespread striatal representational associations with motor performance, extending beyond associative territories to the somatomotor striatum.

### Activity–performance relationships extend to smaller basal ganglia nuclei

Finally, we examined whether the sensitivity of fast-TR fMRI enabled detection of motor performance correlates in smaller basal ganglia nuclei, including the bilateral GPe, GPi, STN and SN (Fig. 6). Across participants and runs, regional PSC showed weak-to-moderate correlations with LISAS in nearly all examined nuclei (*r = 0.16–0.37*)). The strongest association was observed in the contralateral GPi (*r = 0.37, p= 1.6e-04*), together with the ipsilateral STN (r = 0.36, p = 1.8e-04), whereas the left STN did not show a significant correlation (*r=0.16, p=5.0e-02*).

**Figure 6:**
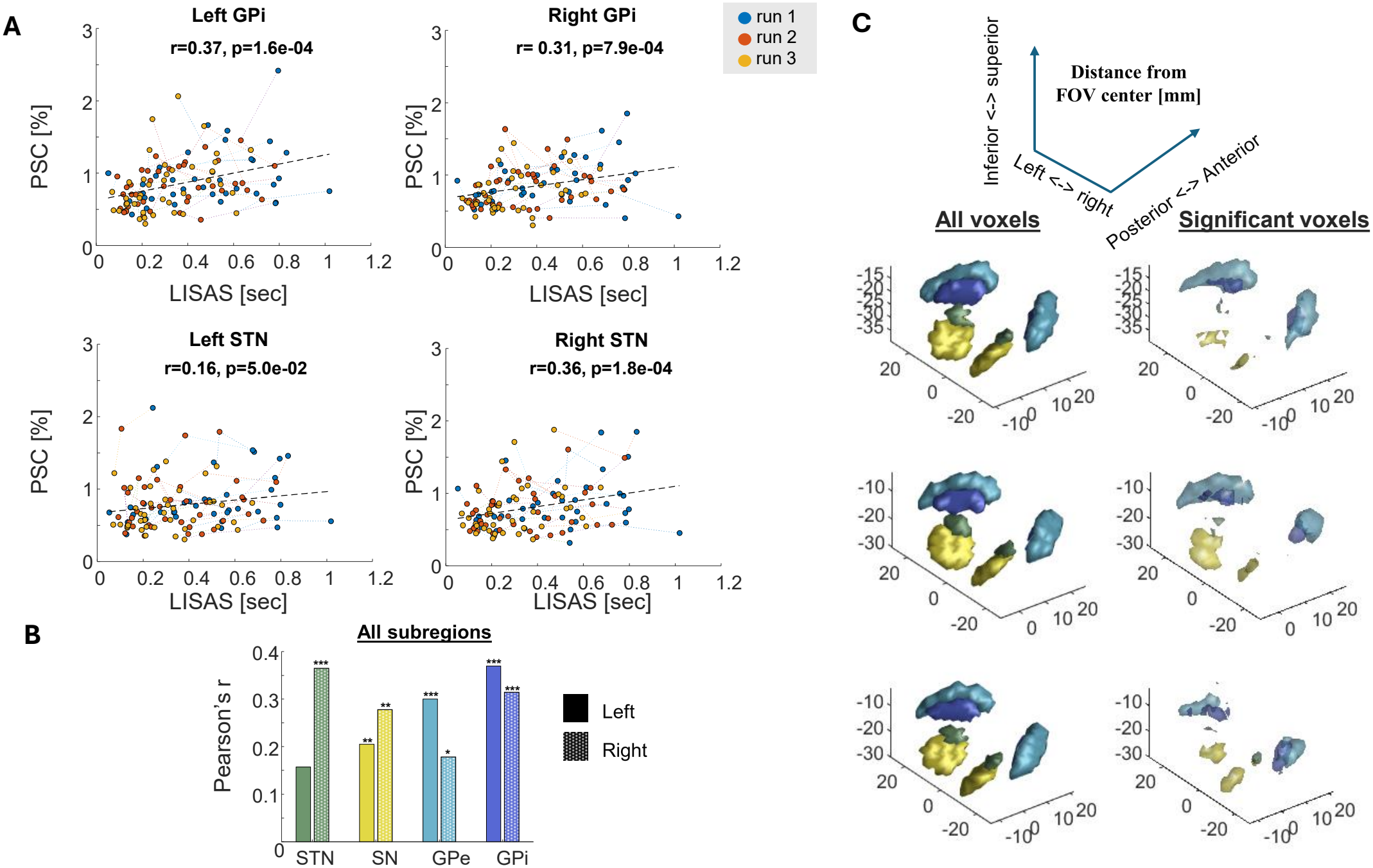
Activity–performance associations across smaller basal ganglia nuclei. A, Scatterplots of percent signal change (PSC) versus motor performance (LISAS) in the bilateral subthalamic nuclei (STN) and internal globus pallidus (GPi). B, Pearson correlation coefficients across the bilateral STN, substantia nigra (SN), GPi and external globus pallidus (GPi). Asterisks indicate significance levels - * for p < 0.05, ** for p<0.01, *** for p<0.001, following FDR correction across eight nuclei. C, 3D rendering of basal ganglia regions of interest and significantly activated voxels in three representative participants. Region colours correspond to those in B.

However, linear mixed-effects models accounting for repeated observations within participants did not identify significant activity–performance associations in these nuclei after correction for multiple comparisons. Thus, although the observed correlations suggest that performance-related functional signals extend beyond the striatum, evidence for associations after accounting for participant-level repeated measures was less robust in these smaller nuclei.

## Discussion

The present study demonstrates that high-sensitivity 7 T fMRI can reveal spatially differentiated relationships between basal ganglia activity and individual motor performance during short-timescale motor sequence learning. By combining rapid temporal sampling (TR = 300 ms), NORDIC PCA denoising and analysis without spatial smoothing, we preserved individual voxelwise information rather than relying on group-averaged activation maps. This approach revealed substantial interindividual variability in striatal activity–performance relationships, with distinct contributions from functionally defined striatal territories. Notably, associative territories exhibited the strongest correlations between mean activity and motor performance, both between and within individuals, whereas multivariate analyses revealed more widespread performance-related representational changes, including within sensorimotor regions.

### High-sensitivity imaging enables anatomically specific individual-level analysis

The high iron content and short T2* relaxation times of several basal ganglia nuclei present substantial challenges for functional MRI. Although 7 T offers increased intrinsic sensitivity, investigating these structures requires optimized acquisition and processing strategies. Here, fast-TR acquisition combined with NORDIC denoising improved TR-normalized temporal signal-to-noise ratio compared with multi-echo imaging and increased the extent of detectable task-related activation across basal ganglia structures.

Importantly, the methodological advantage extends beyond improved signal stability. Conventional group-level analyses frequently employ spatial smoothing and averaging across normalized brains, potentially obscuring localized functional responses and interindividual anatomical variability [11], [12], [27]. By avoiding spatial smoothing and extracting functional responses separately for each participant, our approach preserved local signal differences within the striatum and smaller basal ganglia structures. This enabled investigation of activity–behaviour relationships across functionally differentiated territories without requiring spatial correspondence of activation patterns across individuals.

### Striatal activity reflects individual motor performance

Motor performance improved substantially across successive learning runs, accompanied by decreasing striatal activity. Importantly, striatal percent signal change (PSC) correlated positively with reaction time and the integrated speed–accuracy measure (LISAS), indicating that participants with poorer performance generally exhibited greater striatal responses. These associations remained significant when repeated measurements were accounted for using linear mixed-effects regression.

### Functional striatal territories exhibit distinct activity–behaviour relationships

A central finding is that activity–performance relationships were not uniformly distributed across the striatum. Functional parcellation revealed stronger within-participant correlations in associative territories, particularly those connected to frontoparietal and default-mode cortical networks, than in the contralateral somatomotor territory. These findings are consistent with the involvement of associative basal ganglia circuits in action selection, sequence organization and performance monitoring during early motor learning [7], [13], [28], [29].

The analysis of learning-related activity changes provided complementary evidence. Correlations between temporal functional activity modulation coefficients and behavioural learning rates were strongest in associative territories, particularly within frontoparietal regions. The partial overlap between task-responsive and temporally modulated voxels further suggests that task-related response magnitude and its modulation with practice may capture partly complementary aspects of motor learning.

These findings highlight the importance of examining functional striatal subdivisions rather than treating the striatum as a homogeneous structure. They also demonstrate how individual-level measurements can reveal anatomically specific activity–behaviour associations that may be attenuated by conventional spatial averaging.

### Representational reorganization extends beyond associative territories

Multivariate representational similarity analysis (RSA) revealed widespread learning-related changes in striatal activity patterns. Representational changes were greater for complex than simple sequences and were most pronounced between the first and second runs, consistent with the rapid behavioral improvements observed during early motor learning. Concurrently, the representational distance between simple and complex sequences decreased with practice, indicating reduced differentiation of their spatial activity patterns.

Importantly, representational dissimilarity correlated with motor performance across a broader distribution of striatal territories than mean PSC, with particularly strong associations in the contralateral somatomotor and frontoparietal regions. Thus, whereas associative territories showed prominent correlations between activity and performance, both associative and sensorimotor regions exhibited substantial performance-related information in their spatial activation patterns. These complementary findings suggest that different aspects of striatal function are associated with motor performance through distinct neural measures. Importantly, both analyses benefited from the preservation of unsmoothed voxelwise information.

### A potential shared striatal activity–performance relationship across individuals and learning stages

Our findings raise the possibility that striatal activity reflects a performance-dependent neural state shared across individuals and learning stages. Under this hypothesis, participants achieving similar motor performance may exhibit comparable striatal responses, regardless of whether that performance is attained initially or through practice. Previous studies have demonstrated relationships between basal ganglia activity and movement accuracy, speed, and learning-related reorganization across striatal territories [7], [8], as well as neural correlates of performance variability during motor sequence acquisition [16]. However, whether interindividual differences and learning-related changes within participants follow a common activity–performance relationship remains unclear. Our findings provide preliminary support for this possibility, as positive associations were observed both between and within participants, without a significant difference between their estimated slopes. Further longitudinal studies are needed to establish whether striatal activity primarily reflects attained motor performance or additional learning-related processes.

### Extension to smaller basal ganglia nuclei and remaining limitations

Beyond the striatum, moderate activity–performance correlations were observed in smaller basal ganglia nuclei, including the globus pallidus, subthalamic nucleus and substantia nigra. However, these associations did not remain significant after accounting for repeated measurements and correcting for multiple comparisons. The weaker statistical evidence may reflect differences in functional involvement, limited measurement reliability or insufficient statistical power, motivating further investigation with optimized acquisition strategies to establish robust individual activity–behaviour relationships in these challenging structures.

### Limitations

Several limitations warrant consideration. Although increased tSNR efficiency indicates improved temporal signal stability, it does not necessarily translate into proportional gains in sensitivity to task-related functional activity, as functional sensitivity also depends on physiological noise, temporal autocorrelation and acquisition efficiency. Nevertheless, the increased extent of detected task-related activation following NORDIC denoising provides complementary evidence of improved functional detectability. Furthermore, while avoiding spatial smoothing preserves local functional information, it places greater demands on anatomical registration, functional parcellation and voxel selection. Future studies incorporating individualized, functionally derived striatal parcellations may further improve anatomical specificity and account for interindividual variability in functional organization. The relatively short learning paradigm also limits conclusions regarding prolonged skill acquisition and memory consolidation. Finally, although the observed correlations reveal relationships between striatal activity and motor performance, they do not establish causality and may also reflect other learning-related processes, such as changes in attention, effort or physiological state.

## Conclusion

Together, our findings demonstrate that combining 7 T fast-TR fMRI, NORDIC denoising and unsmoothed individual-level analysis enables anatomically specific investigation of basal ganglia activity–behaviour relationships. Associative striatal territories showed the strongest correlations between mean activity and motor performance, whereas multivariate analyses revealed broader performance-related representational changes, including within sensorimotor regions. These results highlight the functional heterogeneity of the human striatum and the value of preserving interindividual variability for understanding the neural mechanisms of motor learning. Future studies combining high-sensitivity individual-level imaging with experimental manipulations of performance demands, learning stage or task complexity may help distinguish performance-dependent neural responses from processes specifically associated with learning.

## Methods

### Participants

Forty-two participants were recruited. One was excluded because of reduced vigilance and prolonged lapses in task engagement, and two were excluded from analyses requiring behavioural data because of behaviour recording failures. The final behavioural cohort comprised 39 right-handed participants (22 men; mean age, 30.1 ± 7 years). All participants provided written informed consent and received monetary compensation. The study was approved by the Wolfson Medical Center Helsinki Committee (0183-18-WOMC) and the Weizmann Institute of Science ethics review board.

An independent cohort of four right-handed participants (three men, one woman; mean age, 33.8 ± 2.8 years) underwent both fast-TR and multi-echo fMRI for acquisition benchmarking.

### Motor sequence learning task

Participants completed three functional runs of a visually cued, paced finger-tapping task comprising simple (1-2-3-4-1-2-3-4) and complex (1-3-2-4-3-1-4-2) eight-element sequences. Digits 1–4 corresponded to the index, middle, ring and little fingers of the right hand. Before scanning, participants completed one or two familiarization blocks per condition.

During scanning, visual cues were presented sequentially at 1.5 Hz (667 ms per cue), and participants responded using an MRI-compatible button box. Each run contained 14 interleaved blocks (seven per simple and seven complex blocks), each lasting 16 s and comprising three sequence repetitions (24 presses), followed by 14 s of fixation. Each run lasted 436 s.

### MRI acquisition

Imaging was performed on a 7 T Siemens Terra scanner using a 1Tx/32Rx head coil (NOVA Medical). Structural images were acquired using MP2RAGE[30] with scan parameters: TR = 4,250 ms; echo time (TE) = 1.97 ms; inversion times TI₁/TI₂ = 1,000/3,200 ms; flip angles = 4°/5°; voxel size = 0.8 mm isotropic; field of view = 217 × 230 × 180 mm^3^.

Functional images were acquired using CMRR echo-planar imaging (EPI) [31], [32]. Fast-TR parameters were TR = 300 ms, TE = 12 ms, flip angle = 35°, matrix = 112 × 112, voxel size = 2.05 × 2.05 × 2.2 mm³, 36 slices, GRAPPA factor = 3 and multiband factor = 3. For 14 participants, TR was set to 315 ms, with all other acquisition parameters unchanged. Multi-echo EPI parameters were TR = 1,000 ms, TE = 8.74/22.07/35.40 ms, flip angle = 45°, matrix = 112 × 90, voxel size = 2.14 × 2.14 × 2.2 mm³, 45 slices, GRAPPA factor = 3 and multiband factor = 3.

### NORDIC denoising and pre-processing

NORDIC (NOise Reduction with DIstribution Corrected PCA) denoising was applied before preprocessing using NIFTI_NORDIC[33], with phase images and an 11-voxel patch size for both acquisition protocols[25]. Other parameters remained at their defaults. No spatial smoothing was applied.

Functional volumes were motion-corrected using rigid-body realignment in SPM12 (MATLAB R2024a). For multi-echo data, motion parameters estimated from the first echo were applied to all echoes. Voxelwise T2* values were estimated by mono-exponential fitting of mean echo intensities, and echoes were combined using T2*-weighted optimal combination[34].

tSNR efficiency was calculated as 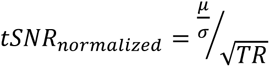 (where μ and σ are the temporal mean and standard deviation, respectively, and TR is expressed in seconds). To remove task-related signal fluctuations affecting temporal signal-to-noise ratio (tSNR), fitted task responses were subtracted from each voxel time series before calculation. Median normalized tSNR was calculated across pooled voxels and participants for each basal ganglia region of interest, acquisition protocol and denoising condition.

### Behavioral analysis

Responses were considered valid when the correct finger was pressed between 333.34 ms before and 1,000 ms after cue onset. Trials without a correct response within this interval were classified as errors. For multiple responses, reaction time (RT) was defined by the last correct press. The first four presses of each block were excluded, and error count, mean RT and RT variability were calculated from the remaining responses. Motor performance was summarized using the Linear Integrated Speed–Accuracy Score (LISAS; [26]):

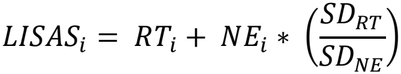

where RT_i_ and NE_i_ represent the mean reaction time and number of errors for block i, respectively, and SD_RT_ and SD_NE_ represent the standard deviations of RT and number of errors calculated across all blocks within a given condition for each participant. Lower LISAS values indicate better motor performance.

### Functional striatal parcellation

The striatum was parcellated using the connectivity-based atlas[27]. Individual T1-weighted images were segmented in SPM12 [35], and inverse nonlinear deformation fields were used to transform atlas labels from MNI152 space into native anatomical space using nearest-neighbor interpolation.

Dorsal and ventral attention territories were combined, yielding five functional subregions per hemisphere: somatomotor, attention, limbic, frontoparietal and default-mode. Masks were subsequently registered to native functional space, resulting in ten striatal regions per participant.

### First-level functional analysis and percent signal change

Task-related activity was estimated separately for each participant using first-level general linear models (GLMs) in SPM12 [35]. Simple and complex task blocks were modelled as boxcar regressors convolved with the canonical hemodynamic response function. Six motion parameters were included as nuisance regressors, and a 128-s high-pass filter was applied. Temporal and dispersion derivatives were omitted, serial autocorrelation modelling was disabled, and the implicit masking threshold was reduced to 10⁻⁴ to retain low-signal subcortical voxels.

The GLM yielded six condition-specific parameter maps (two conditions × three runs), with corresponding contrasts against implicit baseline. Parameter estimates were converted to percent signal change (PSC) using the task coefficient, hemodynamic response scaling factor and run-specific baseline constant [36]. Within each native-space ROI, PSC was averaged across task-responsive voxels (t > 2).

### Striatal activity–behaviour associations

Relationships between PSC and behavioural performance were evaluated using Pearson correlations across participants and runs, separately for simple and complex conditions. First-run correlations were additionally calculated to assess associations using one observation per participant.

To account for repeated measurements, linear mixed-effects models were fitted using MATLAB fitlme, with participant-specific random intercept and slope. Additional models examined LISAS–PSC associations within each functional striatal subregion. P-values were one-taile and corrected across the ten striatal ROIs using the Benjamini–Hochberg false discovery rate (FDR) procedure.

In addition to complex sequence tapping, we examined striatal activity–behaviour associations during simple sequence tapping (Supplementary Fig. S4). Correlations were generally weaker, potentially reflecting lower PSC values, and remained strongest in associative striatal territories.

### Learning-related temporal modulation

Learning-related changes in functional activity were estimated using a secondary first-level GLM incorporating a first-order temporal parametric modulator representing block progression. The corresponding coefficients (β_learning_) quantified linear changes in task-related responses over time.

Within each striatal region, β_learning_ coefficients were averaged across voxels meeting the temporal-modulation contrast threshold (t > 2). Individual behavioural learning rates were estimated by linear regression of LISAS across task blocks using MATLAB polyfit. Functional and behavioural learning rates were correlated across participants using Spearman’s rank correlation, with FDR correction across ten striatal subregions.

### Representational similarity analysis

Representational similarity analysis (RSA) was performed using rsatoolbox (Version: 0.3.2) in Python 3.12 [37]. First-level voxelwise responses were estimated independently for each run using Nilearn’s FirstLevelModel, with boxcar task regressors convolved with the canonical SPM hemodynamic response function and a 128-s discrete cosine high-pass filter [38], [39]. No grand-mean scaling or voxelwise standardization was applied.

Condition-specific parameter estimates and residual time series were extracted from each native-space striatal region. Noise-normalized Mahalanobis distances were calculated using residual-derived precision matrices with shrinkage regularization (prec_from_residuals, shrinkage_eye) [40]. Representational dissimilarity matrices quantified distances between simple and complex conditions and between runs within each condition.

Dissimilarity values for conditions pairs within each subregion were compared using repeated-measures ANOVA, followed by post hoc paired t-tests. P-values were FDR-corrected across ten striatal subregions (q < 0.05).

### Smaller basal ganglia nuclei

The bilateral external and internal globus pallidus (GPe and GPi), subthalamic nucleus (STN) and substantia nigra (SN) were delineated using probabilistic maps from the Amsterdam Ultra-High Field Adult Lifespan (AHEAD) atlas [41].

Atlas maps were transformed into native anatomical space using inverse nonlinear deformation fields. Probabilities below 0.05 were excluded, and each structure probability map was threshold at its median probability to generate discrete masks. Overlapping voxels were resolved hierarchically, excluding GPi voxels from GPe masks and GPe voxels from adjacent striatal masks.

PSC was extracted from task-responsive voxels (t > 2), and activity–behaviour relationships were analyzed using the same correlation and mixed-effects procedures as for the striatum. FDR correction was applied across eight bilateral subcortical ROIs.

## Acknowledgments

We thank the Weizmann Institute’s MRI team—Dr. Edna Furman-Haran, E. Tegareh and N. Oshri—for their assistance with human MRI acquisitions, and Dr. Sagit Shushan for her support with institutional review board (IRB) procedures. We also thank Dr. Noam Saadon-Grosman and Prof. Noam Harel for fruitful scientific discussions. Research in Dr. R. Schmidt’s laboratory was generously supported by the Azrieli Institute for Brain and Neural Sciences, the Helen and Martin Kimmel Institute for Magnetic Resonance Research, the Mike and Valeria Rosenbloom Center for Research on Positive Neuroscience, the Swiss Society Center for Research on Perception and Action, the Brenden-Mann Women’s Innovation Impact Fund and the Mel and Joyce Eisenberg Keefer Chair for New Scientists.

## Supplementary Materials for

**Supplementary Figure S1:**
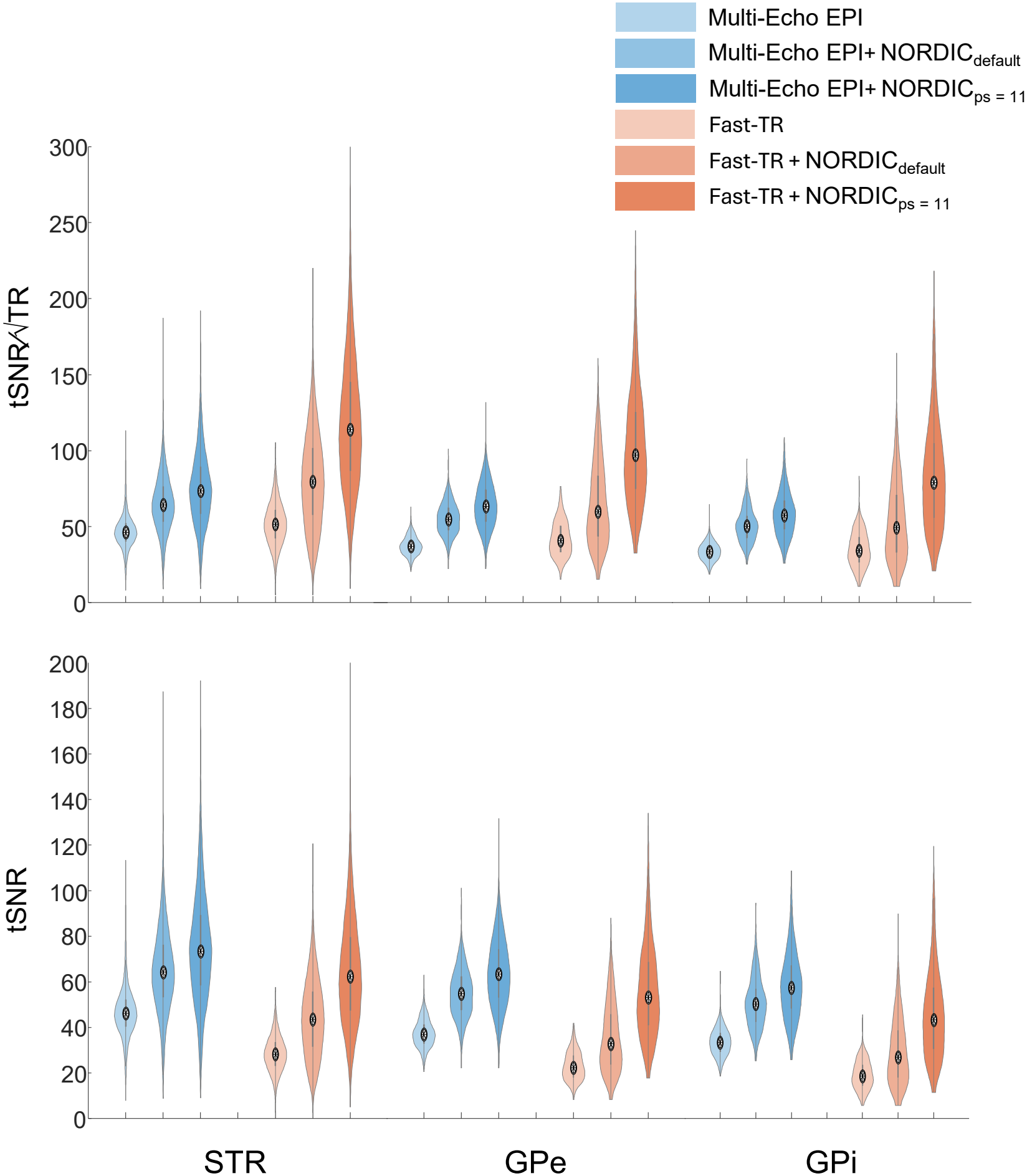
Optimization of NORDIC denoising parameters for fast-TR and multi-echo EPI. Temporal signal-to-noise ratio (tSNR) and tSNR efficiency (tSNR/√TR) for fast-TR and multi-echo EPI acquisitions, without NORDIC denoising and with two NORDIC patch sizes. Data were acquired from four participants, each completing a single task run with both acquisition protocols. NORDIC was applied using either the default 3D patch size (25 voxels for fast-TR and 17 voxels for multi-echo EPI, as determined by *NIFTI_NORDIC*) or a fixed patch size of 11 voxels for both acquisitions.

**Supplementary Figure S2:**
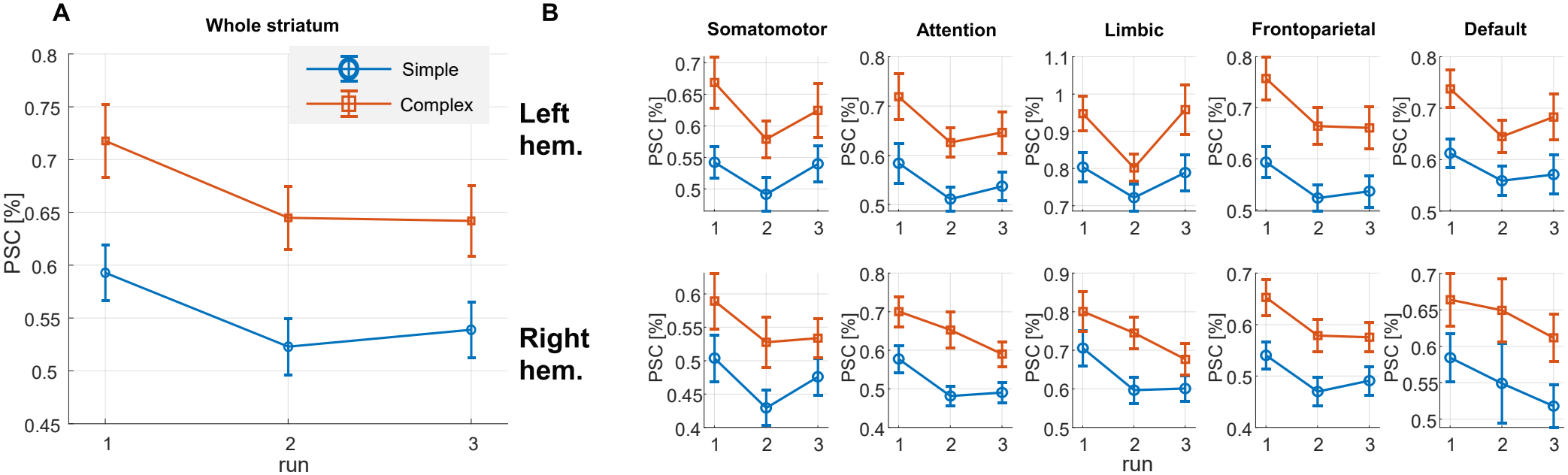
Striatal percent signal change (PSC) decreases across learning runs. A, PSC across runs during simple and complex sequence tapping, averaged across significantly activated striatal voxels (t > 2) identified by the first-level GLM. B, Corresponding PSC changes across runs in each bilateral functional striatal subregion.

**Supplementary Figure S3:**
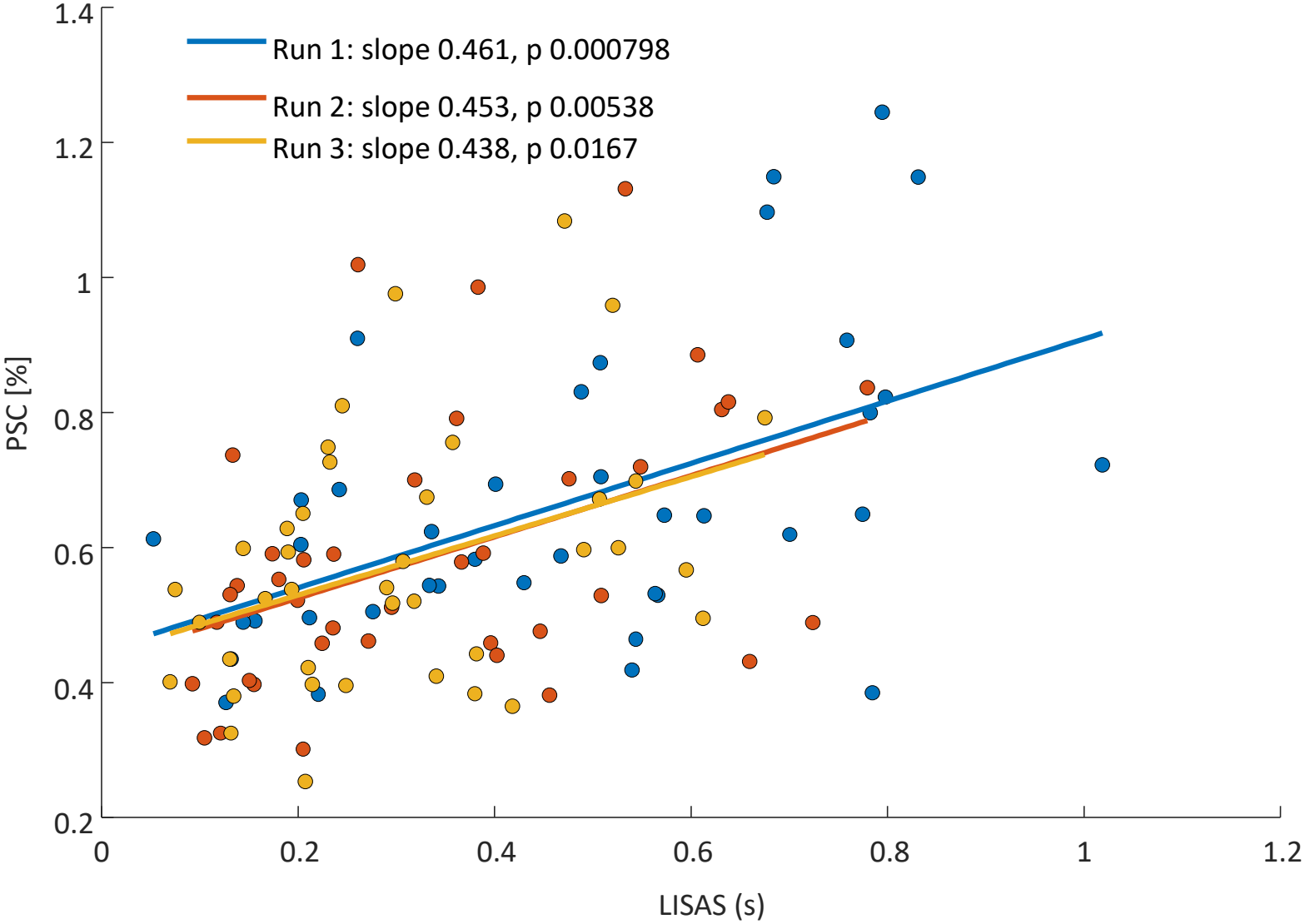
Run-specific activity–performance relationships in the right frontoparietal striatal subregion. Independent linear regressions of PSC against LISAS for each of the three runs in the right frontoparietal territory, which exhibited the strongest activity–performance correlation. Regression slopes and intercepts were similar across runs.

**Supplementary Figure S4:**
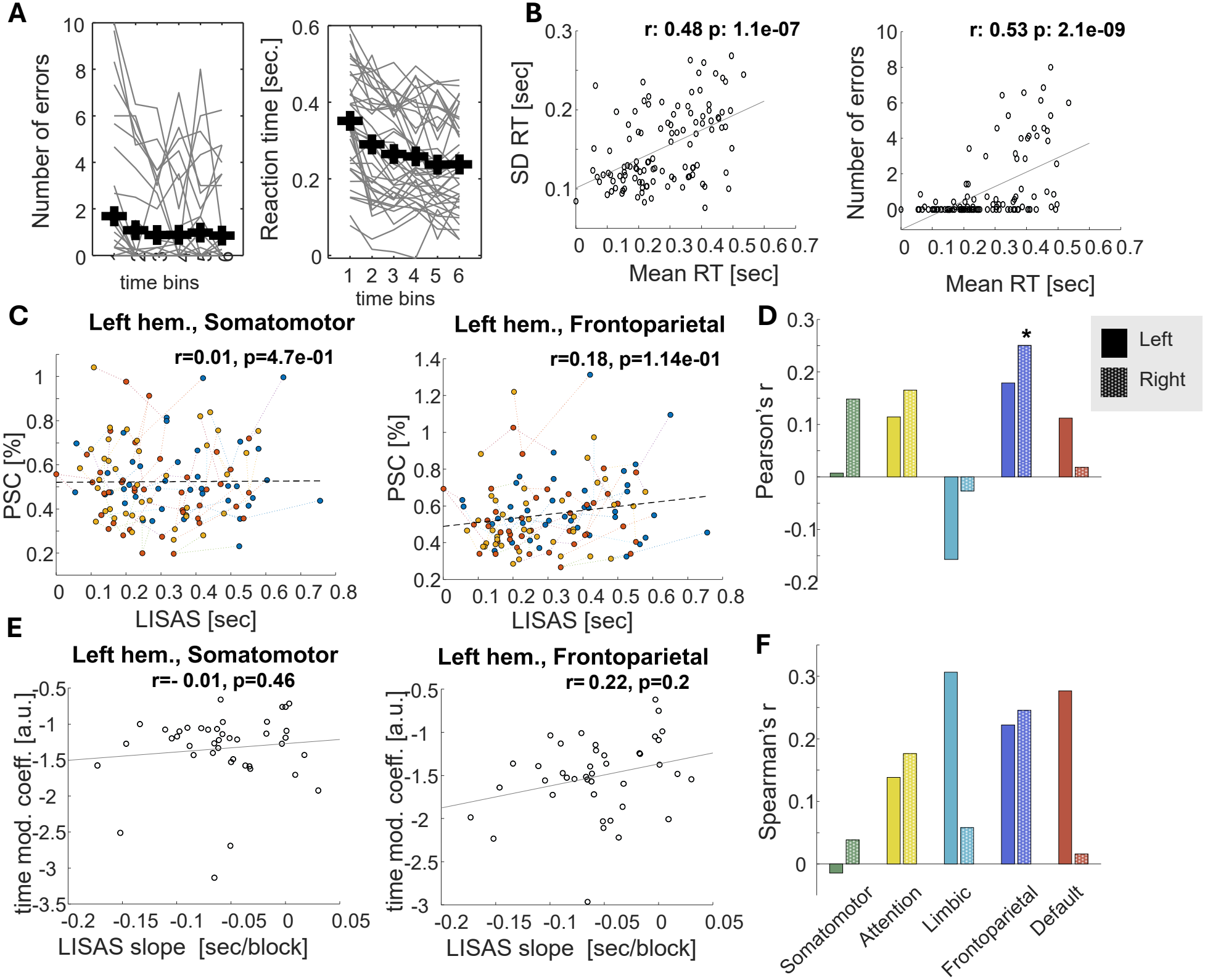
Striatal activity–performance relationships during simple sequence tapping. A, Individual and mean error counts and reaction times across six time points (two per run). B, Correlations between behavioural measures. C–D, Associations between striatal percent signal change (PSC) and motor performance during simple sequence tapping. E–F, Associations between temporal modulation coefficients and behavioral learning rates, quantified using LISAS slopes.

**Supplementary Table S1.** Linear mixed-effects ANOVA statistics for behavioural measures, striatal activity and activity–performance associations. Motor learning was assessed using separate models for mean reaction time (mRT) and number of errors (NE), with data divided into six time-bins (two per run) for each sequence condition. Fixed effects included time bin (continuous), sequence type (categorical: simple or complex) and their interaction (N = 39). Learning-related changes in striatal percent signal change (PSC) were assessed using run number, sequence type and their interaction (N = 41). Activity–performance associations were evaluated separately for four continuous behavioural measures: NE, RT, reaction time standard deviation (SRT) and LISAS (N = 39). Participant-specific random intercepts and temporal slopes accounted for individual differences in baseline responses and learning trajectories. N denotes the number of independent participants; df1 and df2 denote the numerator and denominator degrees of freedom, respectively.

| **Tested Criteria** | **Model** | **rank(X)** | **df1** | **df2** | **F** | **p** |
|---|---|---|---|---|---|---|
| mRT difference between simple and complex sequences | RT ~ time-bin \* **Sequence** + (time-bin \|Subject) | 4 | 1 | 464 | 14.44 | 1.64e-04 |
| mRT reduction along time-bins | RT ~ **time-bin** \* Sequence + (time-bin \|Subject) | 4 | 1 | 464 | 70.84 | 4.86e-16 |
| mRT reduction along time-bins for complex vs. simple sequences | RT ~ **time-bin** \* **Sequence** + (time-bin \|Subject) | 4 | 1 | 464 | 3.49 | 6.25e-02 |
| NE difference between simple and complex sequences | errors ~ time-bin \* **Sequence** + (time-bin \|Subject) | 4 | 1 | 464 | 40.05 | 5.85e-10 |
| NE reduction along time-bins | errors ~ **time-bin** \* Sequence + (time-bin \|Subject) | 4 | 1 | 464 | 30.65 | 5.17e-08 |
| NE reduction along time-bins for complex vs. simple sequences | errors ~ **time-bin** \* **Sequence** + (time-bin \|Subject) | 4 | 1 | 464 | 13.73 | 2.36e-04 |
| PSC difference between simple and complex sequences | PSC ~ Run \* **Sequence** + (Run \|Subject) | 6 | 1 | 240 | 36.82 | 5.01e-09 |
| PSC reduction along time-bins | PSC ~ **Run** \* Sequence + (Run \|Subject) | 6 | 2 | 240 | 6.72 | 1.45e-03 |
| PSC reduction along time-bins for complex vs. simple sequences | PSC ~ **Run** \* **Sequence** + (Run \|Subject) | 6 | 2 | 240 | 0.33 | 7.19e-01 |
| PSC association with LISAS | PSC ~ LISAS + (Run \|Subject) | 2 | 1 | 115 | 12.19 | 6.84e-04 |
| PSC association with NE | PSC ~ NE + (Run \|Subject) | 2 | 1 | 115 | 5.26 | 2.37e-02 |
| PSC association with mRT | PSC ~ mRT + (Run \|Subject) | 2 | 1 | 115 | 12.37 | 6.27e-04 |
| PSC association with SRT | PSC ~ S<sub>RT</sub> + (Run \|Subject) | 2 | 1 | 115 | 5.18 | 2.47e-02 |

**Supplementary Table S2.** Statistical analysis of PSC–LISAS associations across functional striatal subregions during complex sequence tapping. Three statistical analyses were performed: (i) Pearson correlations across participants and runs; (ii) linear mixed-effects (LME) analysis using MATLAB’s *fitlme* function, including participant-specific random intercepts and slopes across runs (PSC ∼ LISAS × Run + (1 + Run | Subject); df = 111); and (iii) the same mixed-effects model with age included as an additional covariate (PSC ∼ LISAS × Run + Age + (1 + Run | Subject); df = 110). Statistical significance was assessed following false discovery rate (FDR) correction across the ten striatal subregions. FP, frontoparietal; DMN, default-mode network.

| ROI |  | Pearson’s correlation |  | Linear mixed-effects model (LME) |  | Age-adjusted LME |  |
| Hemisphere | Subregion | Pearson’s r | p-value | t-value | p-value | t-value | p-value |
|---|---|---|---|---|---|---|---|
| Left | Somatomotor | **0.17** | **4.25e-02** | 0.75 | 2.83e-01 | 0.69 | 2.94e-01 |
| Left | Attention | **0.24** | **5.62e-03** | -0.10 | 4.60e-01 | -0.07 | 4.71e-01 |
| Left | Limbic | 0.07 | 2.39e-01 | -0.58 | 3.15e-01 | -0.66 | 2.94e-01 |
| Left | FP | **0.39** | **4.33e-05** | 1.25 | 1.78e-01 | 1.28 | 1.69e-01 |
| Left | DMN | **0.31** | **8.40e-04** | 1.96 | 6.55e-02 | 1.91 | 6.34e-02 |
| Right | Somatomotor | **0.31** | **8.40e-04** | 1.84 | 6.85e-02 | 1.88 | 6.34e-02 |
| Right | Attention | **0.32** | **7.41e-04** | 2.01 | 6.55e-02 | 1.97 | 6.34e-02 |
| Right | Limbic | **0.17** | **4.25e-02** | 0.80 | 2.83e-01 | 0.63 | 2.94e-01 |
| Right | FP | **0.49** | **1.38e-07** | **3.19** | **9.30e-03** | **3.14** | **1.08e-02** |
| Right | DMN | **0.26** | **3.49e-03** | **2.74** | **1.78e-02** | **2.46** | **3.84e-02** |

**Supplementary Table S3.**
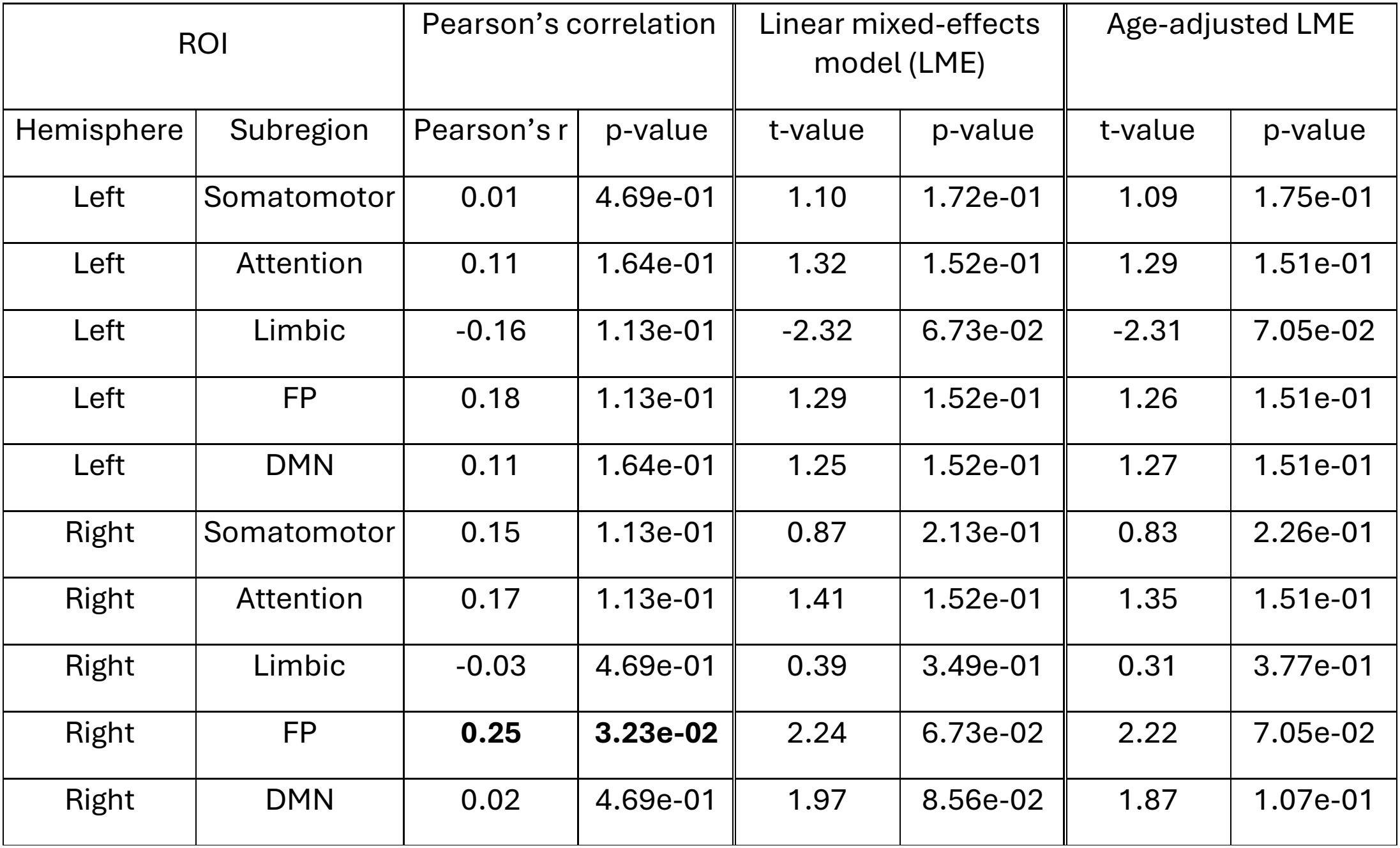
Statistical analysis of PSC–LISAS associations across functional striatal subregions during simple sequence tapping. Three statistical analyses were performed: (i) Pearson correlations across participants and runs; (ii) linear mixed-effects (LME) analysis using MATLAB’s *fitlme* function, including participant-specific random intercepts and slopes across runs (PSC ∼ LISAS × Run + (1 + Run | Subject); df = 111); and (iii) the same mixed-effects model with age included as an additional covariate (PSC ∼ LISAS × Run + Age + (1 + Run | Subject); df = 110). Statistical significance was assessed following false discovery rate (FDR) correction across the ten striatal subregions.

| ROI |  | Pearson’s correlation |  | Linear mixed-effects model (LME) |  | Age-adjusted LME |  |
| Hemisphere | Subregion | Pearson’s r | p-value | t-value | p-value | t-value | p-value |
|---|---|---|---|---|---|---|---|
| Left | Somatomotor | 0.01 | 4.69e-01 | 1.10 | 1.72e-01 | 1.09 | 1.75e-01 |
| Left | Attention | 0.11 | 1.64e-01 | 1.32 | 1.52e-01 | 1.29 | 1.51e-01 |
| Left | Limbic | -0.16 | 1.13e-01 | -2.32 | 6.73e-02 | -2.31 | 7.05e-02 |
| Left | FP | 0.18 | 1.13e-01 | 1.29 | 1.52e-01 | 1.26 | 1.51e-01 |
| Left | DMN | 0.11 | 1.64e-01 | 1.25 | 1.52e-01 | 1.27 | 1.51e-01 |
| Right | Somatomotor | 0.15 | 1.13e-01 | 0.87 | 2.13e-01 | 0.83 | 2.26e-01 |
| Right | Attention | 0.17 | 1.13e-01 | 1.41 | 1.52e-01 | 1.35 | 1.51e-01 |
| Right | Limbic | -0.03 | 4.69e-01 | 0.39 | 3.49e-01 | 0.31 | 3.77e-01 |
| Right | FP | **0.25** | **3.23e-02** | 2.24 | 6.73e-02 | 2.22 | 7.05e-02 |
| Right | DMN | 0.02 | 4.69e-01 | 1.97 | 8.56e-02 | 1.87 | 1.07e-01 |

**Supplementary Table S4.** Associations between striatal activity, motor performance and learning-related changes during complex sequence tapping. Spearman correlations were calculated between temporal modulation coefficients estimated using an additional first-level GLM and behavioural learning rates quantified as LISAS slopes across all task blocks. Between- and within-participant associations were examined by decomposing LISAS into participant-specific means across three runs (between) and deviations from these means (within). A linear mixed-effects (LME) model was fitted with age as a covariate and participant-specific random intercepts and task slopes (PSC ∼ Within + Between + Age + (1 + Run | Subject); df = 113). One-tailed tests were performed, with FDR correction across the ten striatal subregions.

| ROI |  | Learning-rate correlation |  | Within-participant LME |  | Between-participant LME |  |
| Hemisphere | Subregion | ρ (rho) | p-value | t-value | p-value | t-value | p-value |
|---|---|---|---|---|---|---|---|
| Left | Somatomotor | 0.05 | 4.13e-01 | **2.05** | **3.05e-02** | 0.73 | 2.90e-01 |
| Left | Attention | 0.31 | 5.97e-02 | 1.45 | 9.42e-02 | **2.58** | **1.86e-02** |
| Left | Limbic | 0.04 | 4.13e-01 | 0.97 | 1.67e-01 | -0.10 | 4.61e-01 |
| Left | FP | 0.34 | 5.97e-02 | **3.31** | **2.00e-03** | **2.99** | **8.60e-03** |
| Left | DMN | 0.32 | 5.97e-02 | **3.24** | **2.00e-03** | 1.73 | 7.12e-02 |
| Right | Somatomotor | 0.30 | 5.97e-02 | **2.09** | **3.05e-02** | **2.26** | **3.19e-02** |
| Right | Attention | 0.28 | 5.97e-02 | **3.60** | **1.60e-03** | **2.03** | **4.47e-02** |
| Right | Limbic | 0.16 | 2.03e-01 | 1.18 | 1.34e-01 | 0.41 | 3.78e-01 |
| Right | FP | 0.35 | 5.97e-02 | **3.52** | **1.60e-03** | **3.66** | **2.00e-03** |
| Right | DMN | 0.18 | 1.86e-01 | **2.76** | **6.80e-03** | 1.63 | 7.53e-02 |

**Supplementary Table S5.** Associations between striatal activity, motor performance and learning-related changes during simple sequence tapping.. Spearman correlations were calculated between temporal modulation coefficients estimated using an additional first-level GLM and behavioural learning rates quantified as LISAS slopes across all task blocks. Between- and within-participant associations were examined by decomposing LISAS into participant-specific means across three runs (between) and deviations from these means (within). A linear mixed-effects model (LME) was fitted with age as a covariate and participant-specific random intercepts and task slopes (PSC ∼ Within + Between + Age + (1 + Run | Subject); df = 113). One-tailed tests were performed, with FDR correction across the ten striatal subregions.

| ROI |  | Learning-rate correlation |  | Within-participant LME |  | Between-participant LME |  |
| Hemisphere | Subregion | ρ (rho) | p-value | t-value | p-value | t-value | p-value |
|---|---|---|---|---|---|---|---|
| Left | Somatomotor | -0.01 | 4.64e-01 | **1.92** | **3.56e-02** | -0.27 | 3.97e-01 |
| Left | Attention | 0.14 | 3.23e-01 | **2.33** | **1.79e-02** | 0.26 | 3.97e-01 |
| Left | Limbic | 0.31 | 2.00e-01 | 0.62 | 2.99e-01 | -2.33 | 1.07e-01 |
| Left | FP | 0.22 | 2.04e-01 | **3.24** | **2.80e-03** | 0.75 | 3.97e-01 |
| Left | DMN | 0.28 | 2.00e-01 | **2.13** | **2.52e-02** | 0.32 | 3.97e-01 |
| Right | Somatomotor | 0.04 | 4.64e-01 | 0.18 | 4.29e-01 | 0.28 | 3.97e-01 |
| Right | Attention | 0.18 | 2.76e-01 | **2.45** | **1.56e-02** | 0.47 | 3.97e-01 |
| Right | Limbic | 0.06 | 4.64e-01 | **3.23** | **2.80e-03** | -0.90 | 3.97e-01 |
| Right | FP | 0.25 | 2.03e-01 | **2.98** | **4.50e-03** | 1.54 | 3.14e-01 |
| Right | DMN | 0.02 | 4.64e-01 | **4.34** | **2.00e-04** | 0.53 | 3.97e-01 |

**Supplementary Table S6.** Within-condition representational dissimilarity across runs for simple and complex sequences. Student’s t-test results are reported as t-values with corresponding P values in parentheses. Significant representational changes across runs were observed for complex but not simple sequences, with significant changes in all striatal subregions except the ipsilateral somatomotor region. Complex sequences elicited greater representational changes than simple sequences across all subregions. All tests were two-tailed, with FDR correction across the ten striatal subregions.

| Hemisphere | Subregion | Complex sequence | Simple sequence | Complex vs. simple |
|---|---|---|---|---|
| Left | Somatomotor | **4.14 (4.73e-04)** | 0.05 (9.61e-01) | **5.16 (1.02e-05)** |
| Left | Attention | **3.73 (8.79e-04)** | 0.62 (7.69e-01) | **6.09 (7.06e-07)** |
| Left | Limbic | **2.94 (6.20e-03)** | 0.91 (7.69e-01) | **5.26 (8.53e-06)** |
| Left | FP | **5.61 (1.30e-05)** | 1.75 (4.45e-01) | **6.13 (7.06e-07)** |
| Left | DMN | **4.45 (2.44e-04)** | 0.63 (7.69e-01) | **6.52 (5.49e-07)** |
| Right | Somatomotor | 1.28 (2.08e-01) | -0.14 (9.61e-01) | **4.46 (7.13e-05)** |
| Right | Attention | **3.99 (5.87e-04)** | 0.65 (7.69e-01) | **6.10 (7.06e-07)** |
| Right | Limbic | **2.99 (6.15e-03)** | 0.38 (8.85e-01) | **4.81 (2.63e-05)** |
| Right | FP | **5.52 (1.30e-05)** | 1.80 (4.45e-01) | **7.11 (1.76e-07)** |
| Right | DMN | **3.91 (6.20e-04)** | 0.87 (7.69e-01) | **6.13 (7.06e-07)** |

**Supplementary Table S7.**
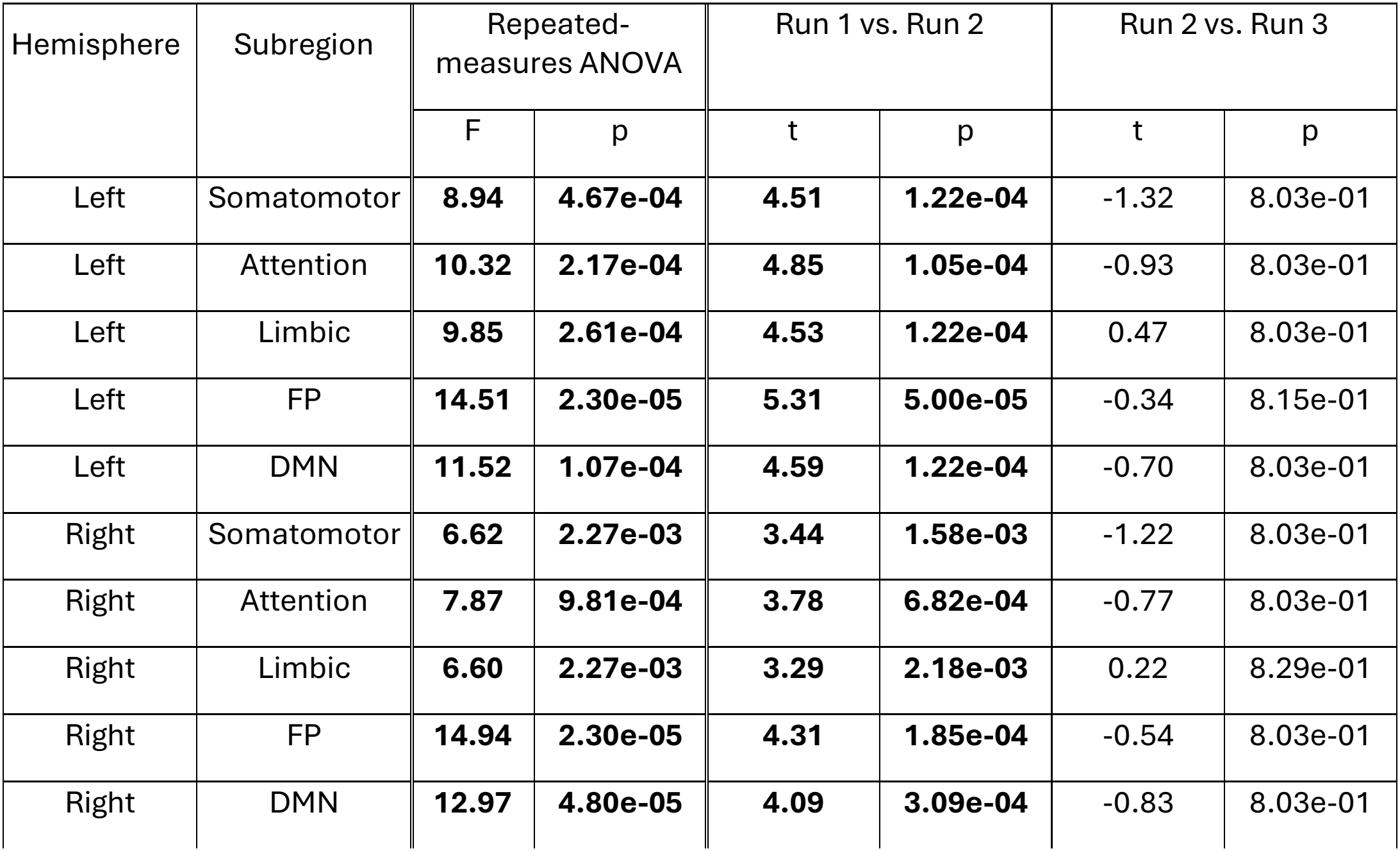
Cross-condition representational dissimilarity between simple and complex sequences across runs. Repeated-measures ANOVA results (F and P values; df = 2, 76) are reported for each functional striatal subregion in both hemispheres. Dissimilarity decreased across runs in all functional striatal subregions. Post hoc paired t-tests (df = 38) revealed significant reductions in dissimilarity between runs 1 and 2, but not between runs 2 and 3. All t-tests were two-tailed, with FDR correction applied across the ten striatal subregions for multiple comparisons.

| Hemisphere | Subregion | Repeated-measures ANOVA |  | Run 1 vs. Run 2 |  | Run 2 vs. Run 3 |  |
|  |  | F | p | t | p | t | p |
|---|---|---|---|---|---|---|---|
| Left | Somatomotor | **8.94** | **4.67e-04** | **4.51** | **1.22e-04** | -1.32 | 8.03e-01 |
| Left | Attention | **10.32** | **2.17e-04** | **4.85** | **1.05e-04** | -0.93 | 8.03e-01 |
| Left | Limbic | **9.85** | **2.61e-04** | **4.53** | **1.22e-04** | 0.47 | 8.03e-01 |
| Left | FP | **14.51** | **2.30e-05** | **5.31** | **5.00e-05** | -0.34 | 8.15e-01 |
| Left | DMN | **11.52** | **1.07e-04** | **4.59** | **1.22e-04** | -0.70 | 8.03e-01 |
| Right | Somatomotor | **6.62** | **2.27e-03** | **3.44** | **1.58e-03** | -1.22 | 8.03e-01 |
| Right | Attention | **7.87** | **9.81e-04** | **3.78** | **6.82e-04** | -0.77 | 8.03e-01 |
| Right | Limbic | **6.60** | **2.27e-03** | **3.29** | **2.18e-03** | 0.22 | 8.29e-01 |
| Right | FP | **14.94** | **2.30e-05** | **4.31** | **1.85e-04** | -0.54 | 8.03e-01 |
| Right | DMN | **12.97** | **4.80e-05** | **4.09** | **3.09e-04** | -0.83 | 8.03e-01 |

## References

[1] E. Dayan and L. G. Cohen, “Neuroplasticity Subserving Motor Skill Learning,” Neuron, vol. 72, no. 3, pp. 443–454, Nov. 2011, doi: 10.1016/j.neuron.2011.10.008.

[2] J. W. Krakauer, A. M. Hadjiosif, J. Xu, A. L. Wong, and A. M. Haith, “Motor Learning,” Comprehensive Physiology, vol. 9, no. 2, pp. 613–663, Apr. 2019, doi: 10.1002/j.2040-4603.2019.tb00069.x.

[3] K. R. Lohse, K. Wadden, L. A. Boyd, and N. J. Hodges, “Motor skill acquisition across short and long time scales: a meta-analysis of neuroimaging data,” Neuropsychologia, vol. 59, pp. 130–141, Jul. 2014, doi: 10.1016/j.neuropsychologia.2014.05.001.

[4] J. Doyon, E. Gabitov, S. Vahdat, O. Lungu, and A. Boutin, “Current issues related to motor sequence learning in humans,” Current opinion in behavioral sciences, vol. 20, pp. 89–97, 2018.

[5] V. B. Penhune and C. J. Steele, “Parallel contributions of cerebellar, striatal and M1 mechanisms to motor sequence learning,” Behavioural brain research, vol. 226, no. 2, pp. 579–591, 2012.

[6] S. L. Rauch et al., “Striatal recruitment during an implicit sequence learning task as measured by functional magnetic resonance imaging,” Human brain mapping, vol. 5, no. 2, pp. 124–132, 1997.

[7] S. Lehéricy et al., “Distinct basal ganglia territories are engaged in early and advanced motor sequence learning,” Proc. Natl. Acad. Sci. U.S.A., vol. 102, no. 35, pp. 12566–12571, Aug. 2005, doi: 10.1073/pnas.0502762102.

[8] J. Reithler, H. I. van Mier, and R. Goebel, “Continuous motor sequence learning: cortical efficiency gains accompanied by striatal functional reorganization,” NeuroImage, vol. 52, no. 1, pp. 263–276, 2010.

[9] K. W. Andersen, K. H. Madsen, and H. R. Siebner, “Discrete finger sequences are widely represented in human striatum,” Sci. Rep., vol. 10, pp. 1–12, 2020.

[10] E. Drori, S. Berman, and A. A. Mezer, “Mapping microstructural gradients of the human striatum in normal aging and Parkinson’s disease,” Sci. Adv., vol. 8, no. 28, p. eabm1971, Jul. 2022, doi: 10.1126/sciadv.abm1971.

[11] Y. Tian, D. S. Margulies, M. Breakspear, and A. Zalesky, “Topographic organization of the human subcortex unveiled with functional connectivity gradients,” Nature Neuroscience, vol. 23, no. 11, pp. 1421–1432, 2020, doi: 10.1038/s41593-020-00711-6.

[12] H. L. Kosakowski, N. Saadon-Grosman, J. Du, M. C. Eldaief, and R. L. Buckner, “Human striatal association megaclusters,” Journal of Neurophysiology, vol. 131, no. 6, pp. 1083–1100, 2024.

[13] S. Suzuki, V. M. Lawlor, J. A. Cooper, A. R. Arulpragasam, and M. T. Treadway, “Distinct regions of the striatum underlying effort, movement initiation and effort discounting,” Nature Human Behaviour, vol. 5, no. 3, pp. 378–388, 2021.

[14] S. Magon et al., “Short timescale modulation of cortical and cerebellar activity in the early phase of motor sequence learning: an fMRI study,” Brain Imaging Behav, vol. 14, no. 6, pp. 2159–2175, Dec. 2020, doi: 10.1007/s11682-019-00167-8.

[15] V. Tomassini et al., “Structural and functional bases for individual differences in motor learning,” Hum Brain Mapp, vol. 32, no. 3, pp. 494–508, Mar. 2011, doi: 10.1002/hbm.21037.

[16] G. Albouy et al., “Neural correlates of performance variability during motor sequence acquisition,” Neuroimage, vol. 60, no. 1, pp. 324–331, Mar. 2012, doi: 10.1016/j.neuroimage.2011.12.049.

[17] D. I. Anderson, K. R. Lohse, T. C. V. Lopes, and A. M. Williams, “Individual differences in motor skill learning: Past, present and future,” Hum Mov Sci, vol. 78, p. 102818, Aug. 2021, doi: 10.1016/j.humov.2021.102818.

[18] G. de Hollander, M. C. Keuken, W. van der Zwaag, B. U. Forstmann, and R. Trampel, “Comparing functional MRI protocols for small, iron-rich basal ganglia nuclei such as the subthalamic nucleus at 7 T and 3 T,” Human Brain Mapping, vol. 38, no. 6, pp. 3226–3248, 2017, doi: 10.1002/hbm.23586.

[19] A. M. Puckett, S. Bollmann, B. A. Poser, J. Palmer, M. Barth, and R. Cunnington, “Using multi-echo simultaneous multi-slice (SMS) EPI to improve functional MRI of the subcortical nuclei of the basal ganglia at ultra-high field (7T),” NeuroImage, vol. 172, pp. 886–895, May 2018, doi: 10.1016/j.neuroimage.2017.12.005.

[20] S. Miletić, P.-L. Bazin, N. Weiskopf, W. van der Zwaag, B. U. Forstmann, and R. Trampel, “fMRI protocol optimization for simultaneously studying small subcortical and cortical areas at 7 T,” NeuroImage, vol. 219, p. 116992, 2020, doi: 10.1016/j.neuroimage.2020.116992.

[21] L. T. Dowdle, G. Ghose, C. C. C. Chen, K. Ugurbil, E. Yacoub, and L. Vizioli, “Statistical power or more precise insights into neuro-temporal dynamics? Assessing the benefits of rapid temporal sampling in fMRI,” Prog Neurobiol, vol. 207, p. 102171, Dec. 2021, doi: 10.1016/j.pneurobio.2021.102171.

[22] Y. Chai, J. O. S. Goh, and B. P. Sutton, “Resolving mesoscale brainstem-prefrontal-striatal pathways underlying decisions upon salient events using submillimeter-resolution fMRI,” Nat. Commun., 2026, doi: 10.1038/s41467-026-72605-3.

[23] Q. Yue, A. T. Newton, and R. Marois, “Ultrafast fMRI reveals serial queuing of information processing during multitasking in the human brain,” Nat. Commun., vol. 16, no. 1, p. 3057, 2025.

[24] S. Moeller et al., “NOise reduction with DIstribution Corrected (NORDIC) PCA in dMRI with complex-valued parameter-free locally low-rank processing,” NeuroImage, vol. 226, p. 117539, Feb. 2021, doi: 10.1016/j.neuroimage.2020.117539.

[25] L. Vizioli et al., “Lowering the thermal noise barrier in functional brain mapping with magnetic resonance imaging,” Nat Commun, vol. 12, no. 1, p. 5181, Aug. 2021, doi: 10.1038/s41467-021-25431-8.

[26] A. Vandierendonck, “A comparison of methods to combine speed and accuracy measures of performance: A rejoinder on the binning procedure,” Behav Res, vol. 49, no. 2, pp. 653–673, Apr. 2017, doi: 10.3758/s13428-016-0721-5.

[27] E. Y. Choi, B. T. T. Yeo, and R. L. Buckner, “The organization of the human striatum estimated by intrinsic functional connectivity,” Journal of Neurophysiology, vol. 108, no. 8, pp. 2242–2263, Oct. 2012, doi: 10.1152/jn.00270.2012.

[28] J. Jankowski, L. Scheef, C. Huppe, and H. Boecker, “Distinct striatal regions for planning and executing novel and automated movement sequences,” NeuroImage, vol. 44, no. 4, pp. 1369–1379, Feb. 2009, doi: 10.1016/j.neuroimage.2008.10.059.

[29] A. Brovelli, B. Nazarian, M. Meunier, and D. Boussaoud, “Differential roles of caudate nucleus and putamen during instrumental learning,” NeuroImage, vol. 57, no. 4, pp. 1580–1590, Aug. 2011, doi: 10.1016/j.neuroimage.2011.05.059.

[30] J. P. Marques, T. Kober, G. Krueger, W. Van Der Zwaag, P.-F. Van De Moortele, and R. Gruetter, “MP2RAGE, a self bias-field corrected sequence for improved segmentation and T1-mapping at high field,” NeuroImage, vol. 49, no. 2, pp. 1271–1281, Jan. 2010, doi: 10.1016/j.neuroimage.2009.10.002.

[31] D. A. Feinberg, A. T. Vu, and A. Beckett, “Pushing the limits of ultra-high resolution human brain imaging with SMS-EPI demonstrated for columnar level fMRI,” NeuroImage, vol. 164, pp. 155–163, Jan. 2018, doi: 10.1016/j.neuroimage.2017.02.020.

[32] D. A. Feinberg et al., “Multiplexed Echo Planar Imaging for Sub-Second Whole Brain FMRI and Fast Diffusion Imaging,” PLoS ONE, vol. 5, no. 12, p. e15710, Dec. 2010, doi: 10.1371/journal.pone.0015710.

[33] https://github.com/SteenMoeller/NORDIC_Raw.

[34] S. Posse et al., “Enhancement of BOLD-contrast sensitivity by single-shot multi-echo functional MR imaging,” Magn. Reson. Med., vol. 42, no. 1, pp. 87–97, Jul. 1999, doi: 10.1002/(SICI)1522-2594(199907)42:1<87::AID-MRM13>3.0.CO;2-O.

[35] K. J. Friston, J. T. Ashburner, S. J. Kiebel, T. E. Nichols, and W. D. Penny, Eds., Statistical Parametric Mapping. Elsevier, 2007. doi: 10.1016/B978-0-12-372560-8.X5000-1.

[36] C. R. Pernet, “Misconceptions in the use of the General Linear Model applied to functional MRI: a tutorial for junior neuro-imagers,” Front. Neurosci., vol. 8, Jan. 2014, doi: 10.3389/fnins.2014.00001.

[37] J. J. Van Den Bosch et al., “A Python Toolbox for Representational Similarity Analysis,” Sep. 23, 2025. doi: 10.7554/eLife.107828.1.

[38] A. Abraham et al., “Machine learning for neuroimaging with scikit-learn,” Front. Neuroinform., vol. 8, 2014, doi: 10.3389/fninf.2014.00014.

[39] Nilearn contributors et al., *nilearn*. (Dec. 01, 2026). Zenodo. (0.3.2). doi: 10.5281/ZENODO.8397156.

[40] A. Walther, H. Nili, N. Ejaz, A. Alink, N. Kriegeskorte, and J. Diedrichsen, “Reliability of dissimilarity measures for multi-voxel pattern analysis,” NeuroImage, vol. 137, pp. 188–200, Aug. 2016, doi: 10.1016/j.neuroimage.2015.12.012.

[41] A. Alkemade et al., “The Amsterdam Ultra-high field adult lifespan database (AHEAD): A freely available multimodal 7 Tesla submillimeter magnetic resonance imaging database,” NeuroImage, vol. 221, p. 117200, 2020, doi: 10.1016/j.neuroimage.2020.117200.

